# Synthesis and Biological Evaluation of Novel Salinomycin Derivatives Targeting Wnt/β-Catenin Signaling in Triple-Negative Breast Cancer

**DOI:** 10.64898/2026.11.26.769544

**Authors:** Pathi Suman, Max von Suskil, Viren Soni, Patrick A. Newport-Ratiu, Christian J. Gee, Lukas von Suskil, Phillip Mastoridis, Manoj K. Pandey, Subash C. Jonnalagadda

## Abstract

Salinomycin has shown encouraging anticancer efficacy against triple-negative breast cancer (TNBC); however, its systemic toxicity constrains its therapeutic potential. In this study, we synthesized two series of novel salinomycin derivatives and assessed their anticancer activities along with the underlying molecular mechanisms in breast cancer models. Initial cytotoxicity screening revealed two lead derivatives, **10a** and **10d**, exhibiting significant growth-inhibitory activity in various breast cancer cell lines. Further characterization revealed that both derivatives induced apoptosis and inhibited clonogenic survival in TNBC cells. The compounds also demonstrated an inhibitory effect on cancer cell migration and endothelial tube formation, accompanied by the modulation of proteins associated with tumor progression, including c-Myc, MMP-9, and VEGF-A. Both derivatives significantly enhanced the cytotoxic effects of the PARP inhibitor olaparib and the chemotherapeutic agent gemcitabine in TNBC cells, thereby supporting their potential utility in combination treatment strategies. Mechanistic investigations have uncovered changes in the phosphorylation of critical components of the Wnt/β-catenin signaling pathway, such as LRP6, GSK3β, and β-catenin. These findings imply that the modulation of this pathway may play a role in their anticancer activities. Moreover, initial *in vivo* tolerability studies demonstrated a decrease in toxicity relative to parental salinomycin, thereby allowing for administration at elevated doses. These findings collectively identify **10a** and **10d** as promising derivatives of salinomycin, exhibiting broad anticancer activities, enhanced preclinical tolerability, and potential applicability in combination therapy for TNBC.

## Introduction

Triple-negative breast cancer (TNBC) is a very aggressive form of breast cancer characterized by the lack of estrogen receptor (ER) and progesterone receptor (PR) expression, together with the overexpression of human epidermal growth factor receptor 2 (HER2). TNBC constitutes around 12-17% of breast cancer instances, characterized by rapid disease progression, an increased risk of metastasis, and frequent therapeutic resistance [1–3]. Despite chemotherapy being a crucial aspect of treatment, the development of drug resistance and the recurrence of disease persistently hinder long-term therapeutic success. Recent developments in targeted treatments, such as poly(ADP-ribose) polymerase (PARP) inhibitors, have broadened therapeutic alternatives for specific individuals; yet, their clinical advantages are frequently limited by molecular eligibility, intrinsic or acquired resistance, and disease heterogeneity. Thus, the development of novel anticancer agents with improved therapeutic properties, particularly those capable of enhancing existing treatments, remains an important priority in TNBC.

Salinomycin, a naturally occurring polyether ionophore historically utilized as a veterinary anticoccidial agent, has surfaced as a potential anticancer treatment due to its capacity to target malignant cells, particularly cancer stem-like populations [4, 5]. A pivotal screening investigation revealed salinomycin as a powerful suppressant of breast cancer stem-like cells, showing significant decreases in stem cell-related traits and tumor-initiating potential in contrast to standard chemotherapy. Subsequent research has shown that salinomycin has several anticancer properties, such as inhibition of cell proliferation, induction of apoptosis, suppression of migratory and invasive phenotypes, and attenuation of angiogenesis-associated signaling [4, 6–10]. The diverse pleiotropic effects render salinomycin a compelling option for addressing aggressive and treatment-resistant cancers like TNBC. However, despite its promising biological activity, the therapeutic advancement of salinomycin has been significantly limited by systemic toxicity, including neurotoxic effects and a restricted safety margin [4]. Thus, structural modification of salinomycin represents a promising strategy to improve its pharmacological properties while preserving its anticancer activity. Previous studies have demonstrated that chemical derivatization of the salinomycin scaffold can generate compounds with altered cytotoxic potency, biological selectivity, and toxicity profiles in various cancer models [7, 11, 12]. In particular, modification of the C1 carboxylic acid functionality provides an opportunity to introduce diverse pharmacophoric groups without extensively disrupting the polyether backbone. The incorporation of heterocyclic moieties and suitable molecular linkers may further influence the biological activity and physicochemical characteristics of these derivatives. Nevertheless, the ability of such structural modifications to retain the broad anticancer effects of salinomycin, enhance its activity in combination with established therapeutics, and improve its tolerability requires further investigation.

Beyond their direct cytotoxic effects, compounds capable of interfering with multiple tumor-promoting processes may offer additional therapeutic advantages in TNBC. Cancer cell survival, clonogenic growth, migration, and angiogenesis contribute to disease progression and treatment failure. Moreover, the ability of residual cancer cells to survive therapeutic exposure and reestablish proliferative populations represents an important obstacle to durable treatment responses. Therefore, evaluating novel salinomycin derivatives solely on the basis of short-term cytotoxicity may not adequately capture their broader anticancer potential. Assessment of apoptosis, clonogenic survival, migratory behavior, and angiogenesis-associated activities provides a more comprehensive framework for characterizing their biological effects. In addition, combining novel agents with established treatments, such as the PARP inhibitor olaparib or the chemotherapeutic agent gemcitabine, may offer opportunities to improve anticancer responses through complementary mechanisms.

The Wnt/β-catenin signaling pathway is an important regulator of several biological processes associated with TNBC progression, including cell proliferation, stemness, epithelial-mesenchymal transition, migration, angiogenesis, and therapeutic resistance [13–15]. Canonical Wnt signaling is regulated through the coordinated activities of low-density lipoprotein receptor-related protein 6 (LRP6), glycogen synthase kinase 3β (GSK3β), and β-catenin. In the absence of pathway activation, β-catenin undergoes phosphorylation by a destruction complex containing adenomatous polyposis coli (APC), axin, casein kinase 1 (CK1), and GSK3β, promoting its ubiquitination and proteasomal degradation [16]. Activation of Wnt signaling disrupts this process, allowing β-catenin accumulation and nuclear translocation, where it interacts with T-cell factor/lymphoid enhancer factor (TCF/LEF) transcription factors to regulate genes involved in tumor progression, including c-Myc, cyclin D1, and other context-dependent downstream effectors [15, 17–19]. Salinomycin has previously been reported to modulate Wnt/β-catenin signaling, suggesting that this pathway may contribute to its diverse anticancer activities [8, 9]. However, whether structurally modified salinomycin derivatives retain similar pathway-modulating properties remains an important question.

In the present study, we designed and synthesized two series of novel salinomycin derivatives, including diacylhydrazide conjugates and heterocyclic conjugates incorporating a glycine linker at the C1 carboxylic acid position. Following initial cytotoxicity screening across a panel of breast cancer cell lines, two promising derivatives, **10a** and **10d**, were selected for further biological characterization. We systematically investigated their effects on cancer cell viability, apoptosis, clonogenic survival, migration, and angiogenesis-associated processes, as well as their ability to enhance the anticancer activities of olaparib and gemcitabine. Finally, we examined their effects on key components of the Wnt/β-catenin signaling pathway to gain insight into potential molecular mechanisms underlying their biological activity. This integrated approach was designed to determine whether structural modification of salinomycin could yield promising anticancer derivatives with retained biological activity, potential utility in combination treatment strategies, and a foundation for further therapeutic development against TNBC.

## Materials and Methods

### Reagents

Unless otherwise specified, all chemicals and solvents were purchased from Avantor or MilliporeSigma and used without further purification. ^1^H and ^13^C nuclear magnetic resonance (NMR) spectra were recorded using a Bruker 400 MHz spectrometer. All glassware used for chemical synthesis was oven-dried at 125 °C and cooled under a nitrogen atmosphere before use. Liquid reagents and solvents were transferred using oven-dried syringes into septum-sealed reaction flasks under nitrogen.

Dulbecco’s Modified Eagle Medium (DMEM; Corning) was obtained from Fisher Scientific (Waltham, MA, USA). Fetal bovine serum (FBS), 0.4% trypan blue solution, and antibiotic-antimycotic solution were purchased from Life Technologies (Carlsbad, CA, USA). Antibodies against BCL-xL (#2762), MCL-1 (#94296), BCL-2 (#3498), caspase-3 (#9662), PARP (#9532), phospho-β-catenin (Ser675; #4176), phospho-β-catenin (Ser33/Ser37/Thr41; #9561), phospho-LRP6 (Ser1490; #2568), GSK-3β (#12456), phospho-GSK-3β (Ser9; #5558), c-Myc (#18583), and MMP-9 (#13667), along with horseradish peroxidase (HRP)-conjugated secondary antibodies, were obtained from Cell Signaling Technology (Danvers, MA, USA). Anti-VEGF-A antibody was purchased from Abcam (Cambridge, UK), and HRP-conjugated anti-β-actin (C4) antibody was obtained from Santa Cruz Biotechnology (Dallas, TX, USA). MTT reagent was purchased from Sigma-Aldrich (St. Louis, MO, USA). Salinomycin and its derivatives were dissolved in dimethyl sulfoxide (DMSO) to prepare 25 mM stock solutions, aliquoted, and stored at −20°C until use.

### Cell Lines and Culture Conditions

Human triple-negative breast cancer (TNBC) cell lines MDA-MB-231, MDA-MB-468, MDA-MB-436, Hs578T, HCC1599, HCC1937, and SUM-159-PT, along with the breast cancer cell lines MCF-7 and ZR-75-1 and human umbilical vein endothelial cells (HUVECs), were either obtained from the American Type Culture Collection (ATCC, Manassas, VA, USA) or other authenticated sources, as applicable. MDA-MB-231, MDA-MB-436, and SUM-159-PT cells were maintained in Dulbecco’s Modified Eagle Medium (DMEM) supplemented with 10% fetal bovine serum (FBS) and antibiotic–antimycotic solution. HCC1599 and HCC1937 cells were cultured in RPMI-1640 medium supplemented with 10% FBS and antibiotic–antimycotic solution. MDA-MB-468 cells were maintained in Leibovitz’s L-15 medium supplemented with 10% FBS at 37 °C without supplemental CO₂. Hs578T cells were cultured in DMEM supplemented with 10% FBS and 10 µg/mL insulin. MCF-7 cells were maintained in Eagle’s Minimum Essential Medium (EMEM) supplemented with 10% FBS and 10 µg/mL insulin, whereas ZR-75-1 cells were cultured in RPMI-1640 medium containing 10% FBS. HUVECs were maintained in Ham’s F-12K medium supplemented with 10% FBS, 0.1 mg/mL heparin, and 30 µg/mL endothelial cell growth supplement. Unless otherwise specified, cells were maintained at 37°C in a humidified atmosphere containing 5% CO₂. Cultures were routinely screened for mycoplasma contamination, and only mycoplasma-negative cells were used for experiments.

### Synthesis of Salinomycin derivatives

#### General procedure for the synthesis of substituted aryl acid hydrazides 2a-l

To a solution of aryl acid (10 mmol) in methanol (70 mL), was added catalytic amount of sulfuric acid (1 mL) at 0°C drop wise and the reaction was allowed to reflux overnight. Upon completion (TLC), methanol was removed under reduced pressure, the resulting residue was diluted with water and neutralized with saturated aqueous sodium bicarbonate solution. The reaction mixture was extracted with ethyl acetate (2 x 20 mL), the combined organic layers were washed with brine (2 x 10 mL) and dried over Na_2_SO_4_. The solvent was removed under reduced pressure to obtain the corresponding substituted methyl esters in 85-93% yield. The crude esters were utilized for the next step without further purification. To a solution of substituted esters (5 mmol) in methanol (25 mL), was added anhydrous hydrazine (25 mmol) at room temperature, and the reaction mixture was refluxed overnight. After completion of the reaction (monitored by TLC), methanol was removed under reduced pressure to obtain the crude compound. The crude compounds were triturated with ether to furnish pure hydrazides **2a-l** as colorless solids in 75-79% yields.

#### General procedure for the synthesis of substituted benzoic acid hydrazides 2m-o

To a solution of methyl 4-(bromomethyl)benzoate (5 mmol) in *N,N*-dimethylformamide (10 mL), was added secondary amine (6 mmol) and potassium carbonate (7.5 mmol) in one portion at room temperature and the reaction was allowed to stir overnight. After completion of the reaction (monitored by TLC), the reaction mixture was diluted with cold water and extracted with diethyl ether (2 x 20 mL). The combined organic layers were washed with cold water (2 x 20 mL), dried over Na_2_SO_4_ and concentrated under reduced pressure to obtain substituted esters as colorless solids in 75-81% yields. The crude esters were utilized in the next step without further purification. To a solution of substituted esters (1 mmol) in methanol (5 mL), anhydrous hydrazine (5 mol) was added at room temperature, and the reaction mixture was refluxed overnight. After completion of the reaction (monitored by TLC), methanol was removed under reduced pressure to obtain the crude compound. The crude compounds were triturated with ether to furnish pure hydrazides **2m-o** as colorless solids in 70-75% yields.

#### General procedure for the synthesis of N,N’-diacylhydrazide conjugates of Salinomycin 3a-o

To a stirred solution of salinomycin sodium (1.0 mmol) in *N*,*N*’-dimethylformamide at 0°C, were added *N*,*N*-diisopropylethylamine (2.0 mmol), HOBt (1.1 mmol), and EDCI (1.1 mmol). The mixture was stirred at same temperature further for 30 minutes. To this mixture was added an appropriate acid hydrazide **2a-o** (1.0 mmol) in one portion. The mixture was stirred at room temperature for 12 to 14 h. Upon completion (TLC), the solvent was removed under reduced pressure, the resulting residue was diluted with water to affect precipitation. The solid was filtered and washed thoroughly with cold water. The crude solid was further purified by using silica gel column chromatography (ethyl acetate/hexanes) to afford *N*,*N*’-diacylhydrazide conjugates of salinomycin **3a-o** as pure compounds in good yields.

### Phenyl hydrazide conjugate 3a

Yield: 72%; white solid; mp 214 – 216 °C; ^1^H NMR (CDCl_3_, 400 MHz): δ (ppm) 9.62 (s, 1H), 8.54 (s, 1H), 8.19 (d, *J* = 8.1 Hz, 2H), 7.42 – 7.54 (m, 1H), 7.39 (t, *J* = 7.5 Hz, 2H), 6.13 (d, *J* = 10.9 Hz, 1H), 6.00 (d, *J* = 10.5 Hz, 1H), 4.38 (t, *J* = 8.8 Hz, 1H), 4.11 (dd, *J* = 6.0, 10.9 Hz, 1H), 4.05 (d, *J* = 6.0 Hz, 1H), 3.94 (d, *J* = 6.7 Hz, 1H), 3.79 – 3.86 (m, 2H), 3.71 (d, *J* = 9.5 Hz, 1H), 3.53 – 3.62 (m, 1H), 2.94 – 3.04 (m, 1H), 2.82 (dt, *J* = 3.6, 11.2 Hz, 1H), 2.36 – 2.52 (m, 3H), 2.23 – 2.35 (m, 1H), 1.99 – 2.10 (m, 1H), 0.86 – 1.97 (m, 46H), 0.77 (d, *J* = 6.8 Hz, 3H), 0.70 (d, *J* = 6.4 Hz, 3H); ^13^C NMR (101 MHz, CDCl_3_): δ (ppm) 214.0, 174.5, 165.9, 133.7, 132.5, 131.8, 128.3, 128.1, 120.6, 106.4, 98.7, 89.6, 80.0, 76.9, 75.2, 74.8, 71.3, 71.2, 68.2, 66.7, 52.7, 46.3, 45.9, 40.4, 38.4, 37.1, 36.4, 32.4, 30.9, 30.2, 29.1, 28.3, 26.8, 26.0, 22.3, 22.1, 20.0, 17.3, 16.4, 15.9, 15.1, 15.0, 14.9, 12.4, 11.1, 8.1, 6.6; HRMS (ESI): *m/z*, calcd. for C_49_H_76_N_2_O_11_ (M+Na)^+^ 891.5340, found 891.5360.

### 2-Pyridyl hydrazide conjugate 3b

Yield: 69%; white solid; mp 194 – 196 °C; ^1^H NMR (400 MHz, CDCl_3_): δ (ppm) 10.54 (s, 1H), 8.89 (s, 1H), 8.57 (d, *J* = 4.8 Hz, 1H), 8.13 (d, *J* = 7.8 Hz, 1H), 7.79 (t, *J* = 7.7 Hz, 1H), 7.38 (dd, *J* = 4.8, 7.5 Hz, 1H), 6.09 (dd, *J* = 2.1, 10.6 Hz, 1H), 5.98 (d, *J* = 10.7 Hz, 1H), 4.42 (t, *J* = 8.3 Hz, 1H), 4.07 – 4.16 (m, 1H), 4.03 (d, *J* = 7.0 Hz, 1H), 3.97 (d, *J* = 7.1 Hz, 1H), 3.82 (q, *J* = 6.6 1H), 3.68 – 3.77 (m, 2H), 3.55 – 3.65 (m, 1H), 2.88 – 2.99 (m, 1H), 2.82 (dt, *J* = 3.6, 11.2 Hz, 1H), 2.68 (d, *J* = 7.0 Hz, 1H), 2.47 (d, *J* = 8.7 Hz, 1H), 2.39 (br s, 1H), 2.25 – 2.36 (m, 1H), 0.81 – 2.14 (m, 47H), 0.78(d, *J* = 6.9 Hz, 3H), 0.69 (d, *J* = 6.6 Hz, 3H); ^13^C NMR (101 MHz, CDCl_3_): δ (ppm) 212.0, 173.7, 162.7, 149.7, 148.4, 136.9, 133.6, 126.2, 122.5, 120.5, 106.4, 98.7, 89.5, 80.0, 76.9, 75.2, 74.7, 71.2, 71.1, 68.6, 66.9, 52.7, 46.1, 45.9, 40.4, 38.5, 37.1, 36.4, 32.5, 30.8, 30.2, 29.2, 28.4, 26.9, 25.8, 22.2 (2C), 20.3, 17.4, 16.8, 15.9, 15.1, 14.7, 14.6, 12.2, 11.3, 8.2, 6.6; HRMS (ESI): *m/z*, calcd. for C_48_H_75_N_3_O_11_ (M+H)^+^ 870.5474, found 870.5473.

### 3-Pyridyl hydrazide conjugate 3c

Yield: 65%; white solid; mp 206 – 208 °C; ^1^H NMR (400 MHz, CDCl_3_): δ (ppm) 9.71 (s, 1H), 9.29 (s, 1H), 8.61 – 8.72 (m, 1H), 8.54 (s, 1H), 8.46 (d, *J* = 8.0 Hz, 1H), 7.22 – 7.31 (m, 1H), 6.08 (d, *J* = 10.8 Hz, 1H), 5.95 (d, *J* = 10.6 Hz, 1H), 4.30 (t, *J* = 9.4 Hz, 1H), 4.06 (dd, *J* = 5.8, 10.8 Hz, 1H), 4.00 (d, *J* = 5.4 Hz, 1H), 3.85 (d, *J* = 5.4 Hz, 1H), 3.73 – 3.82 (m, 2H), 3.61 – 3.68 (m, 1H), 3.49 – 3.55 (m, 1H), 2.91 – 3.00 (m, 1H), 2.72 – 2.81 (m, 1H), 2.30 – 2.46 (m, 3H), 2.18 – 2.30 (m, 1H), 2.00 (t, *J* = 11.1 Hz, 1H), 0.79 – 1.92 (m, 46H), 0.72 (d, *J* = 6.8 Hz, 3H), 0.65 (d, *J* = 6.3 Hz, 3H); ^13^C NMR (101 MHz, CDCl_3_): δ (ppm) 214.6, 174.6, 164.4, 152.5, 149.8, 135.4, 133.8, 128.4, 123.0, 120.4, 106.4, 98.7, 89.6, 80.2, 76.9, 75.3, 74.8, 71.3, 71.2, 68.1, 66.6, 52.4, 46.1, 45.7, 40.4, 38.3, 37.2, 36.4, 32.4, 30.9, 30.2, 29.2, 28.3, 26.8, 25.9, 22.2, 22.1, 19.8, 17.3, 16.4, 15.9, 15.2, 15.0, 14.9, 12.3, 10.9, 8.1, 6.6. HRMS (ESI): *m/z*, calcd. For C_48_H_75_N_3_O_11_ (M+Na)^+^ 892.5294, found 892.5285.

### 4-Pyridyl hydrazide conjugate 3d

Yield: 74%; white solid; mp 191 – 193 °C; ^1^H NMR (400 MHz, CDCl_3_): δ (ppm) 9.85 (s, 1H), 8.67 – 8.80 (m, 2H), 8.71 (s, 1H), 8.09 (d, *J* = 5.1 Hz, 2H), 6.16 (d, *J* = 10.4 Hz, 1H), 6.03 (d, *J* = 10.3 Hz, 1H), 4.37 (t, *J* = 9.2 Hz, 1H), 4.04 – 4.18 (m, 2H), 3.80 – 3.97 (m, 3H), 3.71 (d, *J* = 9.7 Hz, 1H), 3.58 (d, *J* = 11.7 Hz, 1H), 2.99 – 3.07 (m, 1H), 2.80 – 2.91 (m, 1H), 2.40 – 2.59 (m, 3H), 2.25 – 2.38 (m, 1H), 2.07 (t, *J* = 11.2 Hz, 1H), 0.83 – 1.99 (m, 46H), 0.80 (d, *J* = 6.7 Hz, 3H), 0.73 (d, *J* = 6.4 Hz, 3H); ^13^C NMR (101 MHz, CDCl_3_): δ (ppm) 214.6, 174.6, 163.9, 150.4, 139.8, 133.8, 121.9, 120.4, 106.4, 99.0. 89.6, 80.1, 76.7, 75.2, 74.8, 71.2, 71.1, 68.0, 66.6, 52.3, 45.8, 45.6, 40.3, 38.2, 37.1, 36.4, 32.4, 31.0, 30.1, 29.2, 28.2, 26.7, 26.0, 22.2, 22.1, 19.7, 17.2, 16.3, 16.0, 15.2, 15.1, 15.0, 12.2, 10.8, 8.1, 6.6; HRMS (ESI): *m/z*, calcd. For C_48_H_75_N_3_O_11_ (M+Na)^+^ 892.5294, found 892.5320.

### 3-Chloro-4-Pyridyl hydrazide conjugate 3e

Yield: 60%; white solid; mp 218 – 220 °C; ^1^H NMR (400 MHz, CDCl_3_): δ (ppm) 9.80 (s, 1H), 8.71 (s, 1H), 8.47 (d, *J* = 4.6 Hz, 1H), 7.94 – 8.06 (m, 2H), 6.14 (d, *J* = 10.7 Hz, 1H), 6.01 (d, *J* = 10.7 Hz, 1H), 4.32 (t, *J* = 9.5 Hz, 1H), 4.05 – 4.12 (m, 2H), 3.79 – 3.91 (m, 3H), 3.68 (d, *J* = 9.4 Hz, 1H), 3.56 (d, *J* = 11.8 Hz, 1H), 2.97 – 3.05 (m, 1H), 2.82 (dt, *J* = 3.2, 10.8 Hz, 1H), 2.36 – 2.54 (m, 3H), 2.25 – 2.36 (m, 1H), 2.03 – 2.11 (m, 1H), 0.81 – 2.01 (m, 46H), 0.77 (d, *J* = 6.6 Hz, 3H), 0.71 (d, *J* = 6.2 Hz, 3H); ^13^C NMR (101 MHz, CDCl_3_): δ (ppm) 214.9, 174.6, 162.9, 152.5, 150.3, 143.0, 133.9, 123.2, 120.4, 106.5, 98.7, 89.6, 80.2, 76.9, 75.3, 74.8, 71.2, 71.1, 68.1, 66.6, 52.3, 45.9, 45.6, 40.3, 38.3, 37.2, 36.5, 32.4, 30.9, 30.2, 29.1, 28.3, 26.8, 26.0, 22.2, 22.1, 19.7, 17.3, 16.3, 16.0, 15.2, 15.1, 15.0, 12.2, 10.9, 8.1, 6.6. HRMS (ESI): *m/z*, calcd. for C_48_H_74_ClN_3_O_11_ (M+Na)^+^ 926.4904, found 926.4943.

### 4-Tolyl hydrazide conjugate 3f

Yield: 68%; white solid; mp 212 – 214 °C; ^1^H NMR (400 MHz, CDCl_3_): δ (ppm) 9.57 (s, 1H), 8.50 (s, 1H), 8.10 (d, *J* = 8.1 Hz, 2H), 7.20 (d, *J* = 8.2 Hz, 2H), 6.15 (dd, *J* = 1.8, 10.7 Hz, 1H), 6.02 (d, *J* = 10.9 Hz, 1H), 4.40 (t, *J* = 9.0 Hz, 1H), 4.13 (dd, *J* = 6.1, 10.7 Hz, 1H), 4.04 – 4.09 (m, 1H), 3.96 (d, *J* = 6.8 Hz, 1H), 3.80 – 3.88 (m, 2H), 3.72 (d, *J* = 9.6 Hz, 1H), 3.56 – 3.63 (m, 1H), 2.96 – 3.07 (m, 1H), 2.84 (dt, *J* = 3.0, 10.9 Hz, 1H), 2.50 (d, *J* = 8.7 Hz, 1H), 2.26 – 2.45 (m, 3H), 2.40 (s, 3H), 2.01 – 2.09 (m, 1H), 0.88 – 2.00 (m, 46H), 0.79 (d, *J* = 6.9 Hz, 3H), 0.72 (d, *J* = 6.4 Hz, 3H); ^13^C NMR (101 MHz, CDCl_3_): δ (ppm) 213.7, 174.5, 165.9, 142.0, 133.9, 129.8, 128.2, 128.1, 120.4, 106.4, 98.7, 89.7, 80.2, 76.9, 75.2, 74.8, 71.2, 71.1, 68.0, 66.7, 52.4, 46.0, 45.7, 40.4, 38.4, 37.2, 36.5, 32.4, 30.9, 30.1, 29.2, 28.3, 26.8, 26.1, 22.3, 22.1, 21.8, 19.8, 17.3, 16.5, 15.9, 15.2, 15.1, 14.9, 12.3, 10.9, 8.1, 6.6; HRMS (ESI): *m/z*, calcd. for C_50_H_78_N_2_O_11_ (M+Na)^+^ 905.5498, found 905.5471.

### 4-Hydroxyphenyl hydrazide conjugate 3g

Yield: 66%; white solid; mp 148 – 150 °C; 1H NMR (400 MHz, CDCl3): δ (ppm) 9.49 (s, 1H), 9.19 (s, 1H), 8.53 (s, 1H), 8.07 (d, J = 6.8 Hz, 2H), 6.84 (d, J = 8.4 Hz, 2H), 6.14 (d, J = 10.7 Hz, 1H), 6.01 (d, J = 10.7 Hz, 1H), 4.37 (t, J = 8.1 Hz, 1H), 4.07 – 4.15 (m, 1H), 4.05 (d, J = 7.1 Hz, 1H), 3.97 (d, J = 6.3 Hz, 1H), 3.79 – 3.86 (m, 2H), 3.71 (d, J = 9.2 Hz, 1H), 3.57 (d, J = 10.1 Hz, 1H), 2.95 – 3.09 (m, 1H), 2.82 (t, J = 7.4 Hz, 1H), 2.41 – 2.55 (m, 3H), 2.27 – 2.37 (m, 1H), 2.03 – 2.13 (m, 1H), 0.85 – 1.93 (m, 46H), 0.78 (d, J = 6.7 Hz, 3H), 0.72 (d, J = 6.0 Hz, 3H); 13C NMR (101 MHz, CDCl_3_+DMSO-d_6_): δ (ppm) 214.3, 174.4, 165.6, 160.8, 133.6, 129.8, 123.3, 120.4, 115.1, 106.2, 98.6, 89.4, 80.1, 76.6, 74.9, 74.7, 71.1, 70.8, 68.0, 66.6, 52.9, 46.1, 45.9, 40.3, 38.3, 36.9, 36.3, 32.3, 31.1, 29.9, 29.2, 28.1, 26.7, 25.9, 22.2, 21.9, 19.7, 17.1, 16.9, 15.8, 15.1, 14.8(2C), 12.1, 10.8, 7.9, 6.5; HRMS (ESI): m/z, calcd. for C_49_H_76_N_2_O_12_ (M+Na)+ 907.5290, found 907.5270.

### 2-Furyl hydrazide conjugate 3h

Yield: 69%; white solid; mp 208 – 210 °C; ^1^H NMR (400 MHz, CDCl_3_): δ (ppm) 9.71 (s, 1H), 8.54 (s, 1H), 7.47 (s, 1H), 7.25 – 7.32 (m, 1H), 6.46 (s, 1H), 6.14 (d, *J* = 10.6 Hz, 1H), 6.01 (d, *J* = 10.4 Hz, 1H), 4.34 – 4.39 (m, 1H), 4.06 – 4.14 (m, 2H), 3.93 – 4.01 (m, 1H), 3.79 – 3.88 (m, 2H), 3.71 (d, *J* = 9.8 Hz, 1H), 3.53 – 3.60 (m, 1H), 2.93 – 3.04 (m, 1H), 2.75 – 2.86 (m, 1H), 2.50 (d, *J* = 6.9 Hz, 1H), 2.23 – 2.39 (m, 3H), 2.02 – 2.13 (m, 1H), 0.83 – 1.98 (m, 46H), 0.79 (d, *J* = 6.7 Hz, 3H), 0.72 (d, *J* = 4.6 Hz, 3H); ^13^C NMR (101 MHz, CDCl_3_): δ (ppm) 213.1, 174.5, 157.4, 146.9, 144.6, 133.8, 120.4, 114.9, 111.7, 106.4, 98.7, 89.8, 80.1, 76.9, 75.2, 74.8, 71.2, 71.1, 68.0, 66.7, 52.2, 45.9, 45.6, 40.4, 38.4, 37.2, 36.4, 32.4, 30.9, 30.1, 29.1, 28.3, 26.8, 25.7, 22.2, 22.1, 19.8, 17.2, 16.4, 15.9, 15.2, 15.0, 14.9, 12.2, 10.9, 8.1, 6.6. HRMS (ESI): *m/z*, calcd. for C_47_H_74_N_2_O_12_ (M+Na)^+^ 881.5134, found 881.5137.

### 3,4,5-Trihydroxyphenyl hydrazide conjugate 3i

Yield: 57%; white solid; mp 130 – 132 °C; ^1^H NMR (400 MHz, CDCl_3_): δ (ppm) 9.47 (s, 1H), 8.83 (s, 1H), 7.05 (s, 2H), 6.05 (d, *J* = 10.8 Hz, 1H), 5.93 (d, *J* = 10.4 Hz, 1H), 4.20 – 4.33 (m, 1H), 3.89 – 4.10 (m, 3H), 3.72 – 3.81 (m, 1H), 3.59 – 3.71 (m, 2H), 3.39 – 3.47 (m, 1H), 2.85 – 2.97 (m, 1H), 2.71 – 2.82 (m, 1H), 2.57 – 2.64 (m, 1H), 2.49 – 2.64 (m, 2H), 2.35 – 2.45 (m, 1H), 2.14 – 2.28 (m, 1H), 0.76 – 2.04 (m, 46H), 0.70 (d, *J* = 6.8 Hz, 3H), 0.63 (d, *J* = 6.5 Hz, 3H); ^13^C NMR (101 MHz, CDCl_3_): δ (ppm) 214.3, 175.6, 166.9, 145.0, 136.4, 133.5, 123.3, 120.8, 108.4, 106.4, 98.7, 89.6, 79.9, 76.6, 75.1, 74.8, 71.4, 71.2, 68.4, 66.9, 53.0, 46.5, 46.1, 40.4, 38.5, 37.2, 36.3, 32.4, 31.0, 30.2, 29.3, 28.3, 26.8, 26.2, 22.9, 22.2, 20.2, 17.4, 16.8, 16.0, 15.1, 14.9, 14.8, 12.2, 11.2, 8.2, 6.6; HRMS (ESI): *m/z*, calcd. for C_49_H_76_N_2_O_14_ (M+Na)^+^ 939.5189, found 939.5255.

### 2-Methyl-5-nitroimidazolylmethyl *hydrazide conjugate 3j*

Yield: 72%; pale cream solid; mp 119 – 122 °C; ^1^H NMR (400 MHz, CDCl_3_): δ (ppm) 9.81 (s, 1H), 8.48 (s, 1H), 7.81 (s, 1H), 6.14 (dd, *J* = 1.9, 10.7 Hz, 1H), 6.02 (dd, *J* = 1.9, 10.7 Hz, 1H), 4.92 (d, *J* = 16.4 Hz, 1H), 4.74 (d, *J* = 16.5 Hz, 1H), 3.99 – 4.11 (m, 3H), 3.74 – 3.86 (m, 3H), 3.60 (dd, *J* = 2.2, 9.7 Hz, 1H), 3.52 (dd, *J* = 2.6, 12.3 Hz, 1H), 2.98 – 3.10 (m, 1H), 2.72 (dt, *J* = 3.6, 11.2 Hz, 1H), 2.46 – 2.62 (m, 3H), 2.44 (s, 3H), 2.22 – 2.33 (m, 1H), 2.06 – 2.13 (m, 1H), 0.83 – 1.96 (m, 46H), 0.75 (d, *J* = 7.0 Hz, 3H), 0.71 (d, *J* = 6.6 Hz, 3H); ^13^C NMR (101 MHz, CDCl_3_): δ (ppm) 216.4, 174.4, 163.5, 145.6, 133.7, 121.1, 120.7, 109.9, 106.6, 98.7, 89.1, 79.9, 77.2, 75.1, 74.4, 71.3, 70.9, 68.2, 66.6, 52.5, 47.5, 46.2, 45.9, 40.1, 37.9, 36.9, 36.3, 32.2, 30.7, 30.6, 28.8, 28.0, 26.4, 25.7, 22.1, 21.7, 19.4, 17.1, 16.6, 15.7, 14.8, 14.7, 14.5, 13.0, 11.9, 10.6, 7.9, 6.4; ESIMS: m/z calculated for C_48_H_77_N_5_O_13_ (M-H_2_O+H)^+^ 914.55, found 914.76. HPLC purity 95.1%.

### Cinnamyl hydrazide conjugate 3k

Yield: 73%; white solid; mp 223 – 225°C; ^1^H NMR (400 MHz, CDCl_3_,): δ 9.62 (s, 1H), 8.22 (s, 1H), 7.67 (d, *J* = 15.8 Hz, 1H), 7.42 – 7.57 (m, 2H), 7.27 – 7.42 (m, 3H), 6.85 (d, *J* = 15.7 Hz, 1H), 6.10 (d, *J* = 10.6 Hz, 1H), 5.97 (d, *J* = 10.4 Hz, 1H), 4.19 (t, *J* = 8.6 Hz, 1H), 4.01 – 4.09 (m, 2H), 3.89 (d, *J* = 7.0 Hz, 1H), 3.75 – 3.85 (m, 2H), 3.63 (d, *J* = 9.5 Hz, 1H), 3.55 (d, *J* = 12.4 Hz, 1H), 2.94 – 3.09 (m, 1H), 2.74 (t, *J* = 9.9 Hz, 1H), 2.36 – 2.57 (m, 3H), 2.21 – 2.35 (m, 1H), 2.03 – 2.12 (m, 1H), 0.85 – 2.01 (m, 46H), 0.75 (d, *J* = 6.7 Hz, 3H), 0.68 (d, *J* = 6.0 Hz, 3H); ^13^C NMR (CDCl_3_, 101 MHz): δ (ppm) 214.7, 174.3, 164.9, 141.3, 135.4, 133.8, 129.7, 129.0, 128.0, 120.5, 119.4, 106.4, 98.9, 89.7, 80.3, 76.8, 75.2, 74.8, 71.4, 71.2, 68.1, 66.7, 52.8, 46.5, 45.9, 40.4, 38.4, 37.1, 36.7, 32.4, 30.9, 30.2, 29.2, 28.3, 26.7, 26.2, 22.3, 22.1,19.7, 17.3, 16.9, 15.9, 15.2, 14.9, 14.8, 12.2, 10.8, 8.1, 6.6. HRMS (ESI): *m/z*, calcd. for C_51_H_78_N_2_O_11_ (M+Na)^+^ 917.5498, found 917.5489.

### Phenyl semicarbazide conjugate 3l

Yield: 64%; off white solid; mp 124 – 126 °C; ^1^H NMR (400 MHz, CDCl_3_): δ (ppm) 8.53 (s, 1H), 7.96 (s, 1H), 7.42 (d, *J* = 8.1 Hz, 2H), 7.31 (s, 1H), 7.29 – 7.21 (m, 2H), 6.99 (t, *J* = 7.3 Hz, 1H), 6.13 (d, *J* = 10.7 Hz, 1H), 6.02 (d, *J* = 10.7 Hz, 1H), 4.03 – 4.14 (m, 3H), 3.96 (d, *J* = 7.1 Hz, 1H), 3.79 – 3.86 (m, 2H), 3.63 (t, *J* = 11.7 Hz, 2H), 3.04 – 3.15 (m, 1H), 2.74 (t, *J* = 10.2 Hz, 1H), 2.51 – 2.63 (m, 2H), 2.28 – 2.39 (m, 2H), 2.04 – 2.15 (m, 1H), 0.84 – 2.00 (m, 46H), 0.78 (d, *J* = 6.4 Hz, 3H), 0.72 (d, *J* = 5.8 Hz, 3H); ^13^C NMR (101 MHz, CDCl_3_): δ (ppm) 216.3, 175.4, 155.2, 139.2, 133.7, 128.9, 122.6, 120.7, 118.8, 106.5, 98.9, 89.4, 80.2, 76.9, 75.3, 74.7, 71.6, 71.1, 68.5, 66.9, 53.8, 47.2, 46.6, 40.4, 38.4, 37.0, 36.7, 32.5, 30.9, 30.2, 29.3, 28.3, 26.7, 25.9, 22.4, 22.1, 19.9, 17.6, 17.5, 15.9, 15.1, 14.8, 14.6, 12.4, 11.0, 8.1, 6.6. HRMS (ESI): *m/z*, calcd. for C_49_H_77_N_3_O_11_ (M+Na)^+^ 906.5450, found 906.5519.

### 4-Morpholinylmethylphenyl hydrazide conjugate 3m

Yield: 58%; white solid; mp 132 – 134 °C; ^1^H NMR (400 MHz, CDCl_3_): δ (ppm) 9.52 (s, 1H), 8.45 (s, 1H), 8.07 (d, *J* = 6.9 Hz, 2H), 7.29 (d, *J* = 7.3 Hz, 2H), 6.07 (d, *J* = 10.7 Hz, 1H), 5.94 (d, *J* = 10.8 Hz, 1H), 4.31 (t, *J* = 9.1 Hz, 1H), 4.01 – 4.07 (m, 1H), 3.98 (d, *J* = 6.7 Hz, 1H), 3.87 (d, *J* = 6.7 Hz, 1H), 3.74 – 3.79 (m, 2H), 3.57 – 3.70 (m, 5H), 3.48 – 3.57 (m, 1H), 3.45 (s, 2H), 2.90 – 3.00 (m, 1H), 2.70 – 2.80 (m, 1H), 2.16 – 2.46 (m, 8H), 1.93 – 2.04 (m, 1H), 0.80 – 1.89 (m, 46H), 0.71 (d, *J* = 6.5 Hz, 3H), 0.64 (d, *J* = 5.6 Hz, 3H); ^13^C NMR (101 MHz, CDCl_3_): δ (ppm) 213.8, 174.5, 165.8, 141.8, 133.8, 131.6, 128.9, 128.1, 120.4, 106.4, 98.7, 89.6, 80.1, 77.0, 75.2, 74.8, 71.2, 71.1, 68.1, 67.2, 66.7, 63.2, 53.8, 52.5, 46.1, 45.8, 40.4, 38.4, 37.1, 36.4, 32.4, 30.9, 30.2, 29.2, 28.3, 26.8, 26.0, 22.3, 22.1, 19.9, 17.3, 16.4, 15.9, 15.2, 15.1, 14.9, 12.3, 10.9, 8.1, 6.6. HRMS (ESI): *m/z*, calcd. for C_54_H_85_N_3_O_12_ (M+H)^+^ 968.6206, found 968.6245.

### 4-N-Methylpiperazinylmethylphenyl hydrazide conjugate 3n

Yield: 56%; white solid; mp 126 – 128 °C; ^1^H NMR (400 MHz, CDCl_3_): δ (ppm) 9.57 (s, 1H), 8.53 (s, 1H), 8.10 (d, *J* = 8.1 Hz, 2H), 7.33 (d, *J* = 8.1 Hz, 2H), 6.11 (d, *J* = 10.5 Hz, 1H), 5.98 (d, *J* = 10.9 Hz, 1H), 4.31 – 4.39 (m, 1H), 3.90 – 4.14 (m, 3H), 3.78 – 3.83 (m, 2H), 3.68 (d, *J* = 9.5 Hz, 1H), 3.52 – 3.58 (m, 1H), 3.51 (s, 2H), 2.92 – 3.03 (m, 1H), 2.71 – 2.85 (m, 1H), 2.32 – 2.60 (m, 11H), 2.32 (s, 3H), 2.18 – 2.30 (m, 1H), 1.97 – 2.08 (m, 1H), 0.84 – 1.94 (m, 46H), 0.75 (d, *J* = 6.8 Hz, 3H), 0.69 (d, *J* = 6.5 Hz, 3H); ^13^C NMR (101 MHz, CDCl_3_): δ (ppm) 213.9, 174.5, 165.8, 142.3, 133.8, 131.4, 128.8, 128.1, 120.4, 106.4, 98.7, 89.6, 80.1, 77.0, 75.2, 74.8, 71.2, 71.1, 68.1, 66.7, 62.8, 62.7, 55.2, 53.1, 52.5, 46.1, 45.8, 40.4, 38.3, 37.1, 36.4, 32.4, 30.9, 30.1, 29.2, 28.3, 26.8, 26.0, 22.3, 22.1, 19.9, 17.2, 16.4, 15.9, 15.1, 15.0, 14.9, 12.3, 10.9, 8.0, 6.6; HRMS (ESI): *m/z*, calcd. for C_55_H_88_N_4_O_11_ (M+H)^+^ 981.6522, found 981.6569.

### 4-(4-Nitroimidazolyl)methylphenyl hydrazide conjugate 3o

Yield: 57%; white solid; mp 201 – 203 °C; ^1^H NMR (400 MHz, CDCl_3_): δ (ppm) 9.69 (s, 1H), 8.61 (s, 1H), 8.18 (d, *J* = 8.2 Hz, 2H), 7.78 (d, *J* = 1.3 Hz, 1H), 7.54 (d, *J* = 1.6 Hz, 1H), 7.21 (d, *J* = 8.1 Hz, 2H), 6.14 (d, *J* = 10.6 Hz, 1H), 6.01 (d, *J* = 10.7 Hz, 1H), 5.28 (d, *J* = 15.2 Hz, 1H), 5.22 (d, *J* = 15.4 Hz, 1H), 4.36 (t, *J* = 9.1 Hz, 1H), 4.11 (dd, *J* = 5.9, 10.4 Hz, 1H), 4.06 (d, *J* = 6.6 Hz, 1H), 3.90 (d, *J* = 6.7 Hz, 1H), 3.79 – 3.87 (m, 2H), 3.71 (d, *J* = 9.2 Hz, 1H), 3.57 (dd, *J* = 2.1, 11.0 Hz, 1H), 2.94 – 3.06 (m, 1H), 2.84 (dt, *J* = 3.4, 11.0 Hz, 1H), 2.39 – 2.47 (m, 3H), 2.25 – 2.30 (m, 1H), 2.02 – 2.10 (m, 1H), 0.81 – 1.98 (m, 46H), 0.78 (d, *J* = 6.9 Hz, 3H), 0.71 (d, *J* = 6.5 Hz, 3H); ^13^C NMR (101 MHz, CDCl_3_): δ (ppm) 214.5, 174.7, 165.0, 148.4, 137.9, 136.7, 133.8, 133.1, 128.9, 127.5, 120.4, 119.9, 106.4, 98.7, 89.6, 80.1, 76.8, 75.3, 74.8, 71.2, 71.1, 67.9, 66.6, 52.3, 51.7, 45.9, 45.6, 40.3, 38.2, 37.1, 36.4, 32.3, 30.9, 30.1, 29.2, 28.2, 26.8, 25.9, 22.2, 22.1, 19.8, 17.2, 16.3, 15.9, 15.2, 15.1, 14.9, 12.2, 10.9, 8.1, 6.6. HRMS (ESI): *m/z*, calcd. for C_53_H_79_N_5_O_13_ (M+Na)^+^ 1016.5567, found 1016.5579.

### Representative procedure for the synthesis of 1,3,4-thiadiazole conjugate of Salinomycin 10a

To a stirred solution of *N*-boc Glycine **7** (6.0 mmol) in 12 mL DMF at 0°C, was added *N*,*N*-diisopropylethylamine (12.0 mmol) and TBTU (O-(Benzotriazol-1-yl)-*N*,*N*,*N*′,*N*′-tetramethyluronium tetrafluoroborate) (7.2 mmol) and stirred for 0.5 hr. 2-Amino-1,3,4-thiadiazole **6a** (6.0 mmol) was added to the reaction mixture and it was allowed to stir at 25°C overnight. Upon completion (TLC), water was added to the reaction mixture to affect precipitation. The reaction mixture was filtered *in vacuo* and dried overnight. The crude product **8a** was used for the next step without further purification. To a stirred solution of **8a** (6 mmol) in 60 mL CH_2_Cl_2_ at 0°C, was added trifluoroacetic acid (156 mmol) dropwise. The reaction mixture was stirred at 25°C for 0.5 hrs. Upon completion (TLC), the reaction was concentrated *in vacuo* to yield a viscous material that was further purified via trituration in diethyl ether. A white solid was obtained upon filtration *in vacuo* (1.2 g, 83% yield). The crude product **9a** was used for the next step without further purification. Salinomycin sodium **1** (1 mmol) was dissolved in 2 mL DMF and cooled to 0°C. EDCI (2.0 mmol), *N*-Hydroxybenzotriaozle (2.0 mmol), and *N*,*N*-diisopropylethylamine (4.0 mmol) were added to the reaction mixture and stirred for 0.5 hr. Ammonium salt **9a** (2.0 mmol) was added to the reaction and stirred at 25°C overnight. Upon completion (TLC), water was added to the reaction mixture to affect precipitation. The crude product was filtered *in vacuo* and purified via silica gel column chromatography (CHCl_3_: MeOH, 19:1) to furnish (72% yield) of **10a** as a white solid, mp 196-199 °C; ^1^H NMR (400 MHz, CDCl_3_): δ (ppm) 11.8 (brs, 1H), 8.72 (s, 1H), 7.53 (t, *J* = 5.62 Hz, 1H), 6.02 (d, *J* = 10.72 Hz, 1H), 5.92 (d, *J* = 10.64 Hz, 1H), 4.60 (dd, J = 5.7, 17.06 Hz, 1H), 4.48 (dd, *J* = 5.1, 16.98 Hz, 1H), 4.13 (t, *J* = 8.41 Hz, 1H), 3.85 – 4.00 (m, 3H), 3.53 – 3.81 (m, 4H), 2.77 – 2.92 (m, 3H), 2.42 – 2.57 (m, 2H), 2.29 (q, *J* = 10.94, 21.98 Hz, 1H), 2.1 (t, *J* = 10.64 Hz, 1H), 1.13-1.95 (m, 26H), 1.02 (q, J = 12.56, 25.54 Hz, 2H), 0.56 – 0.95 (m, 24H); ^13^C NMR (101 MHz, CDCl_3_): δ (ppm) 213.7, 176.4, 168.7, 158.9, 148.6, 133.0, 120.6, 106.4, 98.7, 88.7, 79.8, 76.8, 75.7, 74.4, 71.3, 70.8, 69.0, 66.9, 54.1, 48.2, 46.7, 43.7, 40.3, 38.8, 36.8, 36.3, 32.6, 30.7, 30.3, 29.1, 28.2, 26.6, 25.9, 22.0, 21.2, 20.5, 17.9, 17.3, 15.7, 14.7, 14.3, 13.9, 12.0, 11.5, 8.0, 6.3. ESIMS: m/z calculated for C_46_H_74_N_4_O_11_S (M-H_2_O+H)^+^ 873.50, found 873.72; HPLC purity 97%.

### 1,2,4-Thiadiazole Conjugate 10b

Yield: 75%; white solid; mp 125 – 127 °C; ^1^H NMR (400 MHz, CDCl_3_): δ (ppm) 11.27 (brs, 1H), 8.28 (s, 1H), 7.43 (t, *J* = 5.4 Hz, 1H), 6.11 (d, *J* = 10.9 Hz, 1H), 6.00 (d, *J* = 10.7 Hz, 1H), 4.63 (dd, *J* = 5.2, 16.8 Hz, 1H), 4.54 (dd, *J* = 5.4, 16.9 Hz, 1H), 4.15 (t, *J* = 8.9 Hz, 1H), 3.96 – 4.08 (m, 2H), 3.91 (d, *J* = 7.5 Hz, 1H), 3.82 (q, *J* = 6.9 Hz, 1H), 3.68 – 3.76 (m, 2H), 3.54 – 3.62 (m, 1H), 2.91 – 2.99 (m, 1H), 2.74 – 2.87 (m, 2H), 2.42 – 2.53 (m, 2H), 2.36 (q, *J* = 11.0 Hz, 1H), 2.14 (t, *J* = 10.9 Hz, 1H), 0.80 – 1.96 (m, 46H), 0.77 (d, *J* = 6.9 Hz, 3H), 0.71 (d, *J* = 6.7 Hz, 3H). ^13^C NMR (101 MHz, CDCl_3_): δ (ppm) 213.6, 176.5, 175.1, 169.7, 157.7, 133.2, 120.6, 106.4, 98.6, 88.9, 79.6, 76.7, 75.8, 74.4, 71.2, 70.8, 68.8, 66.8, 53.4, 47.9, 46.5, 43.3, 40.2, 38.3, 36.8, 36.1, 32.5, 30.7, 30.3, 29.1, 28.1, 26.6, 25.8, 21.9, 21.6, 20.4, 17.4, 17.2, 15.6, 14.7, 14.2, 14.1, 11.9, 11.4, 7.9, 6.3; ESIMS: m/z calculated for C_46_H_74_N_4_O_11_S (M-H_2_O+H)^+^ 873.50, found 873.75. HPLC purity 98.4%.

### 2-Methyl-1,3,4-Thiadiazole Conjugate 10c

Yield: 69%; white solid; mp 138 – 141 °C; ^1^H NMR (400 MHz, CDCl_3_): δ (ppm) 11.36 (br s, 1H), 7.40 (t, *J* = 5.4 Hz, 1H), 6.08 (d, *J* = 10.6 Hz, 1H), 5.97 (d, *J* = 10.7 Hz, 1H), 4.55 (dd, *J* = 5.6, 16.8 Hz, 1H), 4.45 (dd, *J* = 5.3, 17.0 Hz, 1H), 4.07 – 4.16 (m, 1H), 3.94 – 4.04 (m, 3H), 3.76 – 3.86 (m, 1H), 3.59 – 3.74 (m, 3H), 2.89 – 3.10 (m, 2H), 2.81 (dt, *J* = 4.0, 10.8 Hz, 1H), 2.65 (s, 3H), 2.48 – 2.60 (m, 2H), 2.31 – 2.36 (m, 1H), 2.18 – 2.10 (m, 1H), 0.67 – 1.97 (m, 52H); ^13^C NMR (101 MHz, CDCl_3_): δ (ppm) 214.6, 176.2, 168.4, 159.9, 158.9, 132.9, 120.8, 106.3, 98.8, 88.6, 79.3, 76.8, 75.6, 74.2, 71.4, 70.8, 69.2, 66.9, 54.6, 48.6, 47.3, 43.4, 40.3, 38.4, 36.6, 36.3, 32.8, 30.7, 30.4, 29.0, 28.1, 26.6, 25.7, 22.0, 21.9, 20.4, 18.1, 17.4, 15.6, 15.2, 14.6, 14.1, 13.8, 11.9, 11.5, 7.9, 6.3; ESIMS: m/z calculated for C_47_H_76_N_4_O_11_S (M-H_2_O+H)^+^ 887.52, found 887.78. HPLC purity 94.7%.

### 2-Trifloromethyl-1,3,4-Thiadiazole Conjugate 10d

Yield: 72%; white solid; mp 171 – 173 °C; ^1^H NMR (400 MHz, CDCl_3_): δ (ppm) 12.03 (br s, 1H), 7.38 (br s, 1H), 6.09 (d, *J* = 10.8 Hz, 1H), 6.00 (d, *J* = 10.7 Hz, 1H), 4.49 – 4.59 (m, 2H), 3.92 – 4.15 (m, 4H), 3.78 – 3.87 (m, 1H), 3.61 – 3.76 (m, 3H), 3.04 – 3.16 (m, 1H), 2.78 – 2.96 (m, 3H), 2.48 – 2.59 (m, 1H), 2.29 – 2.41 (m, 1H), 2.17 (t, *J* = 10.3 Hz, 1H), 0.82 – 2.00 (m, 46H), 0.76 (d, *J* = 6.8 Hz, 3H), 0.70 (d, *J* = 6.7 Hz, 3H). ^13^C NMR (101 MHz, CDCl_3_): δ (ppm) 215.4, 176.5, 169.1, 160.8, 151.4 (q, *J* = 38.8 Hz), 132.8, 121.2, 118.8 (q, *J* = 273.4 Hz), 106.4, 98.9, 88.8, 78.5, 76.8, 75.9, 74.2, 71.5, 70.9, 69.1, 66.9, 54.4, 48.9, 47.7, 43.5, 40.4, 38.3, 36.6, 36.1, 32.9, 30.6, 30.5, 28.9, 28.0, 26.5, 25.7, 22.0, 21.9, 20.5, 17.8, 17.5, 15.7, 14.6, 13.9, 13.8, 11.9, 11.6, 7.6, 6.3; ESIMS: m/z calculated for C_47_H_73_F_3_N_4_O_11_S (M-H_2_O+H)^+^ 941.49, found 941.71. HPLC purity 97.4%.

### N-Phenylacetamide Conjugate 10e

Yield: 76%; white solid; mp 113 – 115 °C; ^1^H NMR (400 MHz, CDCl_3_): δ (ppm) 9.23 (s, 1H), 7.58 (d, *J* = 7.7 Hz, 2H), 7.24 – 7.30 (m, 2H), 7.06 (t, *J* = 7.5 Hz, 1H), 6.95 (t, *J* = 4.8 Hz,1H), 6.11 (dd, *J* = 2.1, 10.8 Hz, 1H), 6.02 (dd, *J* = 1.6, 10.7 Hz, 1H), 4.40 (dd, *J* = 5.4, 16.3 Hz, 1H), 4.14 (dd, *J* = 4.1, 16.3 Hz, 1H), 4.08 (dd, *J* = 5.4, 9.8 Hz, 1H), 4.00 – 4.04 (m, 1H), 3.89 – 3.95 (m, 2H), 3.80 (q, *J* = 6.8 Hz, 1H), 3.67 – 3.76 (m, 2H), 3.53 – 3.59 (m, 1H), 3.39 (d, *J* = 6.2 Hz, 1H), 2.93 – 3.04 (m, 1H), 2.81 – 2.90 (m, 1H), 2.59 – 2.65 (m, 1H), 2.27 – 2.43 (m, 2H), 1.99 – 2.10 (m, 1H), 0.73 – 1.99 (m, 49H), 0.71 (d, *J* = 6.8 Hz, 3H). ^13^C NMR (101 MHz, CDCl_3_): δ (ppm) 215.2, 176.0, 167.9, 138.3, 132.8, 128.7, 123.8, 121.1, 119.5, 106.4, 98.9, 88.4, 78.5, 76.8, 76.0, 74.4, 71.6, 70.8, 68.9, 67.1, 55.2, 49.6, 47.6, 44.8, 40.4, 38.6, 36.8, 36.4, 32.8, 30.6, 30.4, 28.9, 27.9, 26.4, 25.9, 22.4, 21.9, 20.4, 18.1, 17.5, 15.6, 14.6, 13.7, 13.6, 12.0, 11.3, 7.5, 6.3; ESIMS: m/z calculated for C_50_H_78_N_2_O_11_ (M-H_2_O+H)^+^ 865.56, found 865.79. HPLC purity 97.4%.

### N-2-pyridylacetamide Conjugate 10f

Yield: 78%; cream solid; mp 115 – 118 °C; ^1^H NMR (400 MHz, CDCl_3_): δ (ppm) 8.95 (s, 1H), 8.21 – 8.25 (m, 1H), 8.13 – 8.17 (m, 1H), 7.61 – 7.67 (m, 1H), 7.12 (t, *J* = 5.2 Hz, 1H), 6.95 – 7.01 (m, 1H), 6.11 (dd, *J* = 2.2, 10.8 Hz, 1H), 5.99 (dd, *J* = 1.6, 10.7 Hz, 1H), 4.61 (dd, *J* = 5.7, 16.7 Hz, 1H), 4.28 (dd, *J* = 4.6, 16.7 Hz, 1H), 4.11 – 4.19 (m, 1H), 3.96 – 4.06 (m, 2H), 3.91 – 3.92 (m, 1H), 3.78 – 3.87 (m, 1H), 3.57 – 3.74 (m, 3H), 2.98 – 3.09 (m, 2H), 2.84 (dt, *J* = 4.4, 11.3 Hz, 1H), 2.55 – 2.61 (m, 1H), 2.30 – 2.47 (m, 2H), 2.10 – 2.19 (m, 1H), 0.81 – 2.01 (m, 46H), 0.77 (d, *J* = 6.9 Hz, 3H), 0.69 (d, *J* = 6.8 Hz, 3H); ^13^C NMR (101 MHz, CDCl_3_): δ (ppm) 213.8, 176.0, 168.6, 151.3, 147.8, 137.9, 133.1, 120.6, 119.5, 113.8, 106.3, 98.8, 88.5, 79.9, 76.8, 75.5, 74.4, 71.3, 70.8, 68.9, 67.0, 54.7, 48.5, 46.9, 44.4, 40.3, 38.5, 36.6, 36.4, 32.6, 30.6, 30.3, 29.0, 28.1, 26.5, 25.8, 22.2, 21.9, 20.3, 18.4, 17.4, 15.6, 14.7, 14.2, 13.8, 12.0, 11.3, 7.9, 6.3. ESIMS: m/z calculated for C_49_H_77_N_3_O_11_ (M+Na)^+^ 906.55, found 906.80. HPLC purity 97.1%.

### N-Quinolinylacetamide Conjugate 10g

Yield: 74%; white solid; mp 132 – 135 °C; ^1^H NMR (400 MHz, CDCl_3_): δ (ppm) 10.25 (s, 1H), 8.71 – 8.79 (m, 2H), 8.12 (dd, *J* = 1.7, 8.3 Hz, 1H), 7.45 – 7.52 (m, 2H), 7.41 (dd, *J* = 4.2, 8.3 Hz, 1H), 7.22 (t, *J* = 5.5 Hz, 1H), 6.04 (d, *J* = 10.7 Hz, 1H), 5.95 (d, *J* = 10.9 Hz, 1H), 4.74 (dd, *J* = 5.8, 17.1 Hz, 1H), 4.49 (dd, *J* = 4.8, 17.1 Hz, 1H), 4.04 – 4.24 (m, 2H), 3.89 – 4.03 (m, 2H), 3.72 – 3.81 (m, 2H), 3.55 – 3.66 (m, 2H), 2.95 – 3.06 (m, 2H), 2.86 (dt, *J* = 3.9, 10.7 Hz, 1H), 2.52 – 2.58 (m, 1H), 2.26 – 2.40 (m, 1H), 2.04 – 2.15 (m, 1H), 0.70 – 1.96 (m, 50H), 0.66 (d, *J* = 6.8 Hz, 3H); ^13^C NMR (101 MHz, CDCl_3_): δ (ppm) 213.2, 175.9, 168.5, 147.9, 138.5, 136.1, 134.4, 133.2, 127.8, 127.2, 121.5, 121.5, 120.5, 116.6, 106.3, 98.7, 88.5, 80.1, 76.8, 75.4, 74.4, 71.2, 70.8, 69.2, 67.1, 54.6, 48.2, 46.8, 44.3, 40.2, 38.6, 36.7, 36.5, 32.7, 30.5, 30.2, 28.9, 28.2, 26.6, 25.9, 22.3, 21.9, 20.4, 18.3, 17.4, 15.6, 14.6, 14.5, 13.8, 12.2, 11.4, 8.1, 6.3; ESIMS: m/z calculated for C_53_H_79_N_3_O_11_ (M-H_2_O+H)^+^ 916.57, found 916.87. HPLC purity 94.2%.

### 2-Methyl-4-nitroimidazolylethyl Conjugate 10h

Yield: 65%; pale cream solid; mp 106 – 108 °C; ^1^H NMR (400 MHz, CDCl_3_): δ (ppm) 7.95 (s, 1H), 7.54 (t, *J* = 6.0 Hz, 1H), 6.97 (t, *J* = 5.1 Hz, 1H), 6.11 (dd, *J* = 2.1, 10.7 Hz, 1H), 6.01 (dd, *J* = 1.7, 10.7 Hz, 1H), 4.36 – 4.50 (m, 2H), 4.19 (dd, *J* = 5.4, 16.3 Hz, 1H), 3.99 – 4.08 (m, 3H), 3.93 (d, *J* = 7.9 Hz, 1H), 3.83 (q, *J* = 6.8 Hz, 1H), 3.70 – 3.77 (m, 1H), 3.58 – 3.69 (m, 4H), 3.42 – 3.52 (m, 1H), 3.18 (d, *J* = 6.6 Hz, 1H), 2.95 – 3.07 (m, 1H), 2.75 (dt, *J* = 4.1, 10.9 Hz, 1H), 2.56 – 2.64 (m, 1H), 2.54 (s, 3H), 2.45 (br s, 1H), 2.29 – 2.41 (m, 1H), 2.13 – 2.22 (m, 1H), 0.79 – 1.99 (m, 46H), 0.76 (d, *J* = 6.9 Hz, 3H), 0.71 (d, *J* = 6.8 Hz, 3H); ^13^C NMR (101 MHz, CDCl_3_): δ (ppm) 215.2, 176.1, 171.0, 151.6, 138.5, 133.4, 133.0, 121.3, 106.6, 99.1, 88.6, 79.2, 76.9, 76.4, 74.6, 71.7, 70.9, 69.2, 67.2, 55.2, 49.5, 47.5, 45.4, 43.8, 40.5, 39.4, 38.7, 36.9, 36.4, 32.9, 30.8, 30.6, 29.2, 28.2, 26.7, 26.1, 22.2, 22.1, 20.8, 18.4, 17.7, 15.8, 14.8, 14.3, 14.2, 13.9, 12.2, 11.7, 7.9, 6.5; ESIMS: m/z calculated for C_50_H_81_N_5_O_13_ (M+H)^+^ 960.59, found 960.82. HPLC purity 96.2%.

### MTT cell viability assay

The cytotoxic effects of salinomycin **(1)**, its derivatives **10a** and **10d**, olaparib, and gemcitabine were evaluated in TNBC cell lines MDA-MB-231 and SUM-159-PT using the MTT assay, as previously described [20–22]. The effects of combining salinomycin or its derivatives with olaparib or gemcitabine were also assessed. Briefly, cells were seeded in 96-well plates at a density of 4 × 10³ cells/well in 100 µL of complete growth medium and allowed to adhere overnight. Working solutions of the test compounds were prepared by serial dilution of stock solutions in complete growth medium. For single-agent treatments, cells were exposed to increasing concentrations (0.1, 0.5, 1, 2.5, 5, 10, and 25 µM) of the indicated compounds. For combination treatments, salinomycin or its derivatives were administered with olaparib or gemcitabine at the indicated concentrations (0.1 or 0.5 µM). Treatment solutions were prepared at 2X concentrations for single-agent treatments and 4X concentrations for combination treatments to achieve the desired final concentrations in a total volume of 200 µL per well. All treatments were performed in triplicate. Following 69 h of treatment, MTT reagent was added to each well, and cells were incubated for an additional 3 h to allow formazan crystal formation. The culture medium was subsequently removed, and the resulting formazan crystals were dissolved in dimethyl sulfoxide (DMSO). Absorbance was measured at 570 nm, with background correction at 630 nm, using a BioTek Synergy H1 microplate reader. Cell viability was determined from the background-corrected absorbance values relative to DMSO-treated control, and data were analyzed using GraphPad Prism software.

### Annexin V/7-AAD Apoptosis Assay

Apoptosis was assessed using the Muse® Annexin V & Dead Cell Kit and Muse® Cell Analyzer (Luminex Corporation, Austin, TX, USA), as previously described [21, 23]. Briefly, MDA-MB-231 cells were seeded in six-well plates at a density of 5 × 10⁵ cells/well and allowed to adhere overnight. Cells were subsequently treated with 5 µM **1**, **10a**, or **10d** for 24 h. Following treatment, cells were harvested, stained with Annexin V and 7-aminoactinomycin D (7-AAD) using the manufacturer’s protocol, and incubated for 20 min. Samples were analyzed using the Muse® Cell Analyzer to quantify viable, early apoptotic, late apoptotic, and dead cell populations. Cells were classified as viable (Annexin V⁻/7-AAD⁻), early apoptotic (Annexin V⁺/7-AAD⁻), late apoptotic (Annexin V⁺/7-AAD⁺), or dead (Annexin V⁻/7-AAD⁺) based on their staining profiles.

### Colony-forming assay

The effects of **1** and its derivatives **10a** and **10d** on the clonogenic survival of SUM-159-PT cells were evaluated using a colony formation assay, as previously described [24, 25]. Briefly, cells were seeded in six-well plates at a density of 5 × 10⁵ cells/well and allowed to adhere overnight. Cells were subsequently treated with 5 µM **1**, **10a**, or **10d** for 24 h. Following treatment, cells were harvested, counted, and reseeded at a density of 500 cells/well in duplicate cultures containing 1 mL of complete growth medium. Cells were maintained for 14 days at 37°C in a humidified atmosphere containing 5% CO₂, with medium replaced every 3-4 days. At the end of the incubation period, colonies were fixed with 100% methanol and stained with 0.5% (w/v) crystal violet in 25%(v/v) methanol for 30 min. After washing with deionized water, colonies were counted using an inverted microscope. Plating efficiency and surviving fraction were calculated as previously described [24, 25].

### Western blot analysis

Whole-cell extracts were made by lysing **1**, **10a**, and **10d**-treated cells in RIPA buffer supplemented with protease and phosphatase inhibitor cocktails, as previously described [21, 26]. Lysates were spun at 15,000 RPM for 10 minutes to remove insoluble debris. Supernatants were collected and stored at −80°C until needed. Lysates were resolved using a 4-12% NuPAGE gel (Life Technologies, Carlsbad, CA) under denaturing conditions. Following electrophoresis, the proteins were electro-transferred to PVDF membranes, blotted with the appropriate antibody, and detected using an enhanced chemiluminescence reagent. To save time and samples, multiple proteins were detected sequentially on the same membrane using Thermo Scientific’s Restore Western Blot Stripping Buffer (Waltham, MA). All crucial blots experiments were done at least twice.

### *In vitro* tube formation assay

In vitro angiogenesis assay kit was procured from Abcam (Cambridge, UK). Extracellular matrix plates were made and kept at −20°C. HUVEC cells were cultivated to about 90% confluency before being collected and resuspended in 5% FBS-containing medium. Each well received 1 x 10^4^ cells, with duplicates for the control and each treatment group. Cells were treated with **1**, **10a**, and **10d**. Cells were incubated overnight at 37°C in a 95% humidified environment with 5% CO_2_. Following incubation, staining dye was applied and incubated for 30 minutes under the same circumstances before being analyzed with fluorescence microscopy according to the manufacturer’s protocol. Photographs were taken, analyzed using imageJ software, and graphs were created.

### Wound healing assay

The wound-healing experiment was run in duplicates to assess changes in MDA-MB-231 cell migration. In brief, 0.5 x 10^4^ cells were planted in each well of a 6-well plate with 1 mL DMEM supplemented with 10% FBS and left to adhere overnight. Wounds were carefully produced over the cell monolayer surface using a 200μL pipette tip. To maintain uniform wound size, consistent angles and pressure were used. Following scratch, wells were washed twice with PBS before 0-hour photos were collected using Leica inverted microscope. For consistent repeat imaging locations, imaging sites were designated on the bottom of the plate. Following imaging, PBS was suctioned and supplementary growth media was applied. Compound **1**, **10a**, and **10d** were then added to the respective groups at a final concentration of 5μM. For 24 hours, cells were incubated in a 95% humidified environment with 5% CO_2_. Following incubation, cells were washed twice with PBS before being photographed after 24 hours. Using imaging software (imageJ), the wound gap area was estimated at many locations for both time points, the percent migration was calculated, and a graph was displayed.

### Determination of *in-vivo* maximum tolerated dose

All animal experiments were approved by the Institutional Animal Care and Use Committee (IACUC) of Rowan University and conducted at the Animal Research Facility of Cooper Medical School of Rowan University (CMSRU), Camden, NJ, USA, in accordance with institutional animal care and use guidelines. Five-week-old athymic BALB/c mice were obtained from Harlan Laboratories (Indianapolis, IN, USA) and maintained under institutional animal care conditions. Mice were randomly assigned to treatment groups (n = 3 per dose group). Sterile preparations of **1** and its derivatives **10a** and **10d** were prepared at a concentration of 15 mg/mL in DMSO every two weeks. Compounds were administered intraperitoneally twice weekly, beginning at 25 mg/kg body weight. Toxicity was defined as mortality or body weight loss exceeding 10% of the initial body weight. If a dose met either toxicity criterion, the dose was reduced by 5 mg/kg and evaluated in a new cohort of three mice. Dose de-escalation continued until a dose was identified at which all animals tolerated eight injections over four weeks without meeting the predefined toxicity criteria. The highest dose meeting these criteria was designated the operational maximum tolerated dose (MTD). At the conclusion of the study, animals were euthanized in accordance with institutional guidelines.

## Results

### Synthesis of salinomycin conugates

A series of salinomycin derivatives were synthesized with various modifications at the C1 position of the molecule **Fig.1A**. One of the modifications achieved was the synthesis of the acid hydrazides utilizing the general procedure for substituted aryl acid hydrazides **2a-o**. The substituted aryl acid **4** was refluxed in methanol in the presence of a catalytic amount of sulfuric acid to yield the corresponding methyl esters, which were then reacted with hydrazine in methanol under reflux conditions to yield the resulting substituted aromatic acid hydrazides **2a-l** (**Fig.1B**). Some of the synthesized analogs include phenyl (**2a**), pyridyl (**2b-e**), *p*-tolyl (**2f**), *p*-hydroxyphenyl (**2g**), 2-furyl (**2h**), cinnamyl (**2k**), etc. The three remaining acid hydrazides **2m-o** were synthesized from methyl *p*-bromomethylbenzoate **5**. Reaction of **5** with the respective secondary amines (morpholine, *N*-methylpiperazine, and 4-nitroimidazole respectively) in the presence of potassium carbonate as a base yielded the substituted aminomethyl benzoate esters. The resulting esters were reacted with hydrazine in methanol under reflux conditions to yield the respective substituted aryl acid hydrazides **2m-o** (**Fig.1B**). The synthesized acyl hydrazides **2a-o** reacted with salinomycin sodium salt under amide coupling conditions utilizing HOBt and EDCl as coupling agents in the presence of *N*,*N*-diisopropylethylamine base to provide the desired N, N’-diacylhydrazines **3a-o** in good yield (**Fig.1A**).

**Figure 1.**
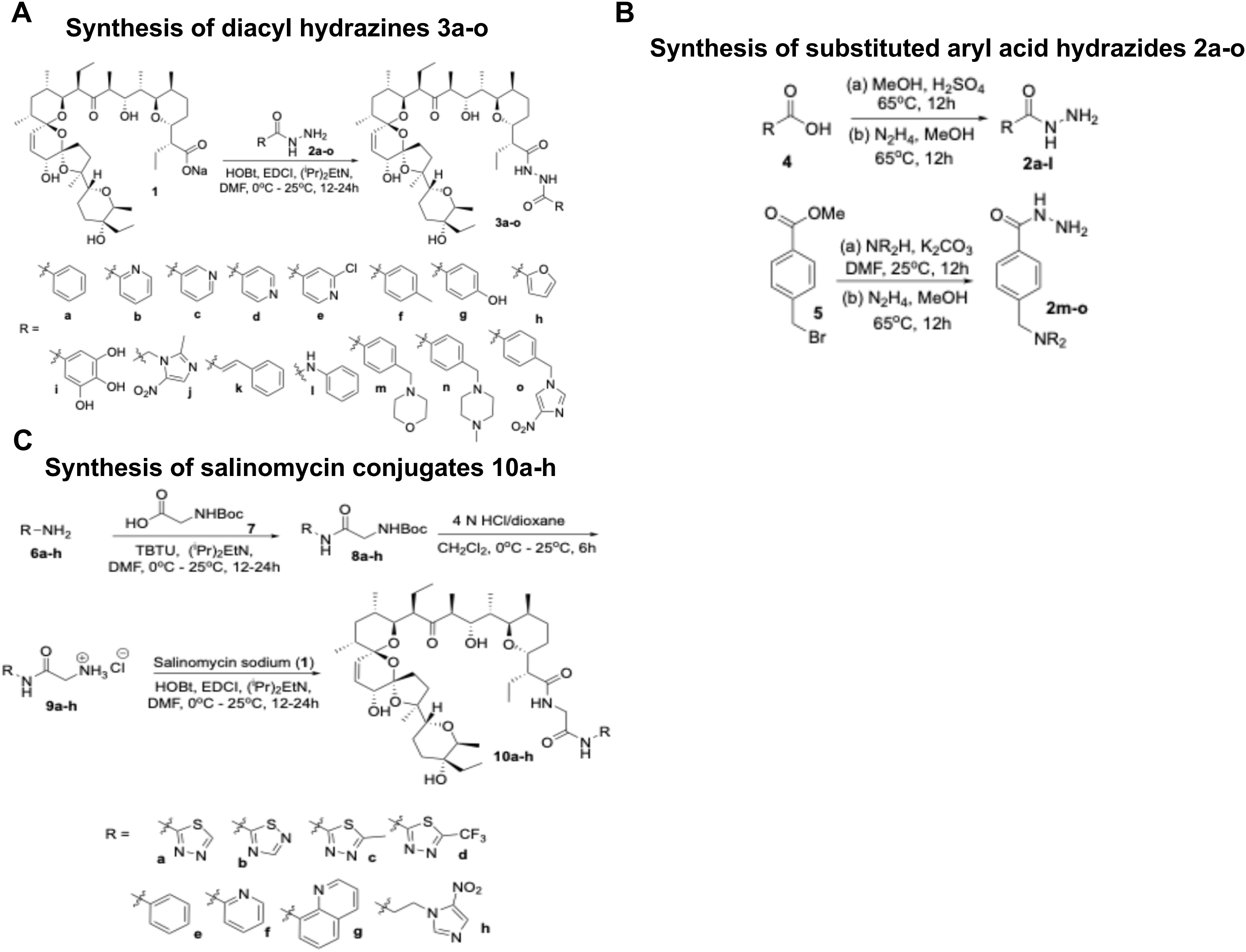
Synthesis of novel salinomycin derivatives. Schematic representation of the synthetic strategies employed to generate salinomycin derivatives. **(A)** Synthesis of N,N′-diacylhydrazine derivatives (3a-o) through coupling of salinomycin with substituted aryl acid hydrazides. **(B)** Synthesis of substituted aryl acid hydrazides (2a-o) used as intermediates in the preparation of salinomycin derivatives. **(C)** Synthesis of salinomycin conjugates (10a-h) using glycine as a linker.

Additional conjugates of salinomycin (**10a–h**) were synthesized via amide coupling protocol as outlined in **Figure 1C** using glycine as a linker. We initiated our synthesis by coupling *N*-Boc glycine **7** with a series of substituted heteroaryl and aryl amines (**6a–h**) using TBTU and Hünig’s base in DMF at room temperature for 12–24 h to afford the corresponding Boc-protected glycinamides (**8a–h**). Deprotection of Boc protecting group was carried out using 4 N HCl in dioxane at 0 °C to room temperature, furnishing the corresponding amine hydrochloride salts (**9a–h**) in good yields. The final salinomycin conjugates (**10a–h**) were obtained via coupling of the deprotected amines (**9a–h**) with salinomycin sodium (**1**) employing EDCI/HOBt-mediated amidation conditions in the presence of Hünig’s base in DMF. The substituent scope included pyridyl, 1,3,4-thiadiazolyl, nitroimidazolyl, and quinolinyl amines (**Figure 1C**).

### Salinomycin derivatives exhibit differential cytotoxic activity and modulate apoptosis-associated proteins in breast cancer cells

To evaluate the anticancer potential of the synthesized salinomycin derivatives, we initially examined the cytotoxic activity of the selected compounds across a panel of breast cancer cell lines, including MDA-MB-231, MDA-MB-468, MDA-MB-431, Hs578T, ZR75, and MCF-7. The half-maximal inhibitory concentrations (IC₅₀) demonstrated considerable variation among the compounds and cell lines (**Fig. 2A**). Notably, derivative **10a** exhibited potent cytotoxic activity against MDA-MB-231 cells, with an IC₅₀ of 1.0 µM, compared with an IC₅₀ greater than 10 µM for parental salinomycin (**1**). Derivative **10d** also demonstrated improved activity in this cell line, with an IC₅₀ of 5.0 µM. In contrast, both derivatives were less potent than parental salinomycin in MDA-MB-468 cells, with IC₅₀ values of 5.0 and 10.0 µM for **10a** and **10d**, respectively, compared with 1.0 µM for **1**. Both derivatives retained cytotoxic activity in the remaining breast cancer models, although their relative potency varied across cell lines. These findings demonstrate that structural modification of salinomycin can preserve or enhance its cytotoxic activity in a cell-line-dependent manner, with **10a** showing particularly promising activity against MDA-MB-231 cells.

**Figure 2.**
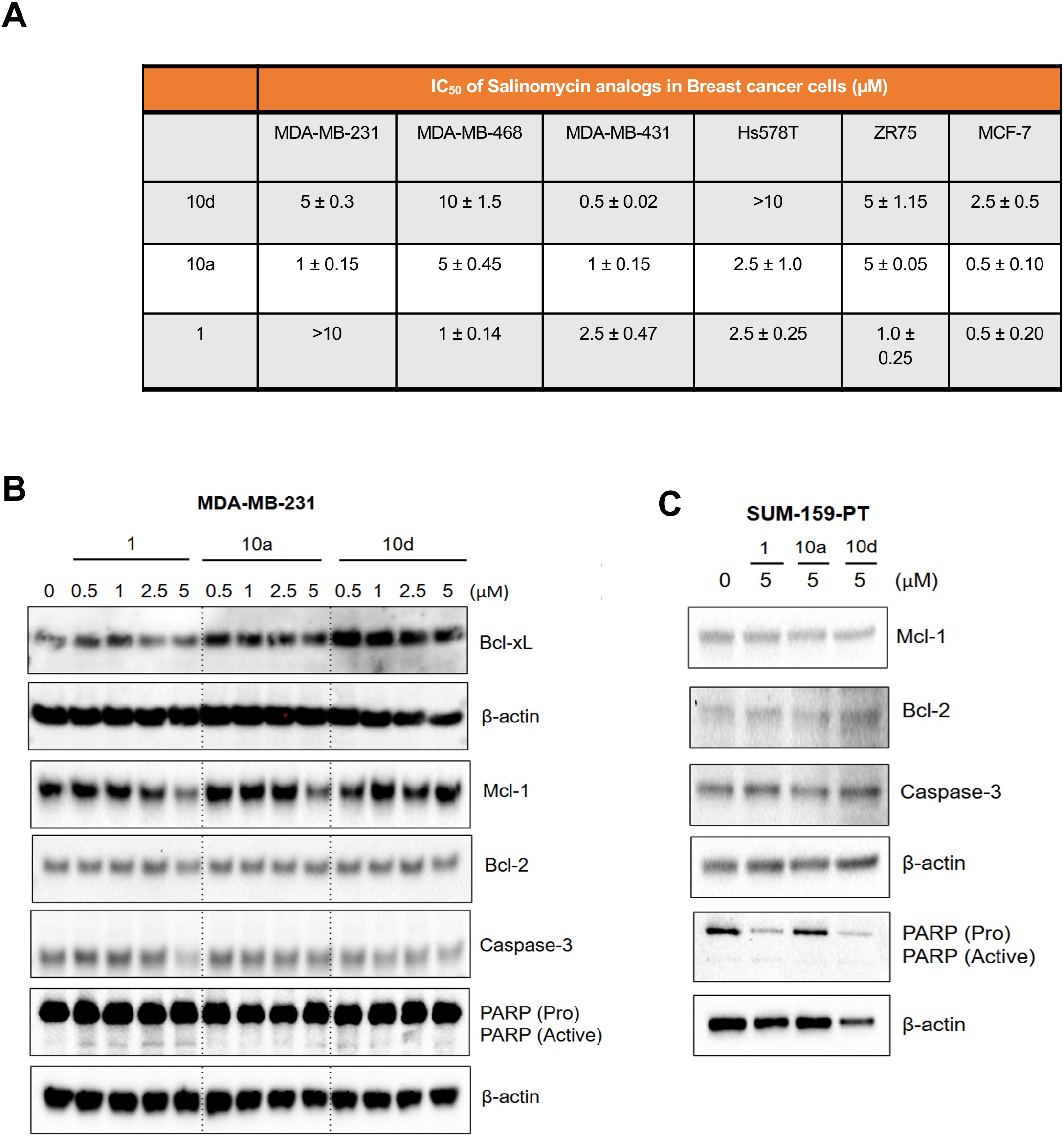
Salinomycin derivatives exhibit cytotoxic activity and modulate apoptosis-associated proteins in breast cancer cells. **(A)** Half-maximal inhibitory concentrations (IC₅₀, µM) of salinomycin (**1**), and derivatives **10a** and **10d** in the indicated breast cancer cell lines, determined using cell viability assays. **(B)** MDA-MB-231 cells were treated with increasing concentrations (0.5, 1, 2.5, and 5 µM) of salinomycin (**1**), **10a**, or **10d**. Whole-cell lysates were subjected to Western blot analysis to examine the expression of Bcl-xL, Mcl-1, Bcl-2, caspase-3, and PARP. **(C)** SUM-159-PT cells were treated with salinomycin (**1**), **10a**, or **10d** (5 µM), followed by Western blot analysis of Mcl-1, Bcl-2, caspase-3, and PARP. β-Actin served as the loading control. Representative immunoblots are shown.

To further investigate the molecular responses associated with these cytotoxic effects, we examined the expression of key apoptosis-regulating proteins following treatment with salinomycin and its derivatives. In MDA-MB-231 cells, Western blot analysis revealed treatment-associated changes in the expression of antiapoptotic proteins Bcl-xL, Mcl-1, and Bcl-2 across increasing concentrations (0.5-5 µM) of the compounds (**Fig. 2B**). However, these changes were not uniformly dose-dependent, suggesting distinct cellular responses to the individual derivatives. Analysis of caspase-3 and PARP showed comparatively limited evidence of consistent proteolytic cleavage across the treatment conditions.

We next examined apoptosis-associated proteins in SUM-159-PT cells following treatment with 5 µM compound **1**, **10a**, or **10d** (**Fig. 2C**). Although the expression of Mcl-1, Bcl-2, and caspase-3 varied among treatment groups, both salinomycin and its derivatives altered the abundance of full-length PARP, with particularly pronounced reductions observed following treatment with salinomycin and **10d**. Collectively, these findings demonstrate that the salinomycin derivatives retain substantial cytotoxic activity and influence apoptosis-associated protein expression in TNBC cells.

### Salinomycin derivatives modulate tumor progression-associated proteins and suppress wound closure in TNBC Cells

Given the aggressive and highly metastatic nature of TNBCs, we next investigated whether salinomycin and its derivatives could modulate proteins associated with tumor progression and metastatic potential. We focused on c-Myc and matrix metalloproteinase-9 (MMP-9), two important regulators of malignant cellular behavior. The c-Myc is a transcription factor involved in cancer cell proliferation, survival, and tumor progression, whereas MMP-9 contributes to extracellular matrix degradation, cellular invasion, and metastatic dissemination [27–29]. Because both proteins are associated with aggressive tumor phenotypes, we examined whether salinomycin derivatives **10a** and **10d** could alter their expression in TNBC cells.

Western blot analysis demonstrated that salinomycin (**1**) and its derivatives modulated c-Myc and MMP-9 expression in MDA-MB-231 cells (**Fig. 3A**). Parental salinomycin produced a concentration-dependent reduction in c-Myc expression, with pronounced suppression at higher concentrations (2.5-5 µM). Derivative **10d** similarly reduced c-Myc expression, particularly at 5 µM, whereas **10a** exhibited a less pronounced and variable response across the tested concentrations. MMP-9 expression was also reduced following salinomycin treatment, while both derivatives produced comparatively modest or variable changes. To determine whether these effects were observed in another TNBC model, we examined SUM-159-PT cells following treatment with 5 µM of each compound. All three compounds reduced MMP-9 expression, whereas changes in c-Myc expression were less pronounced (**Fig. 3B**).

**Figure 3.**
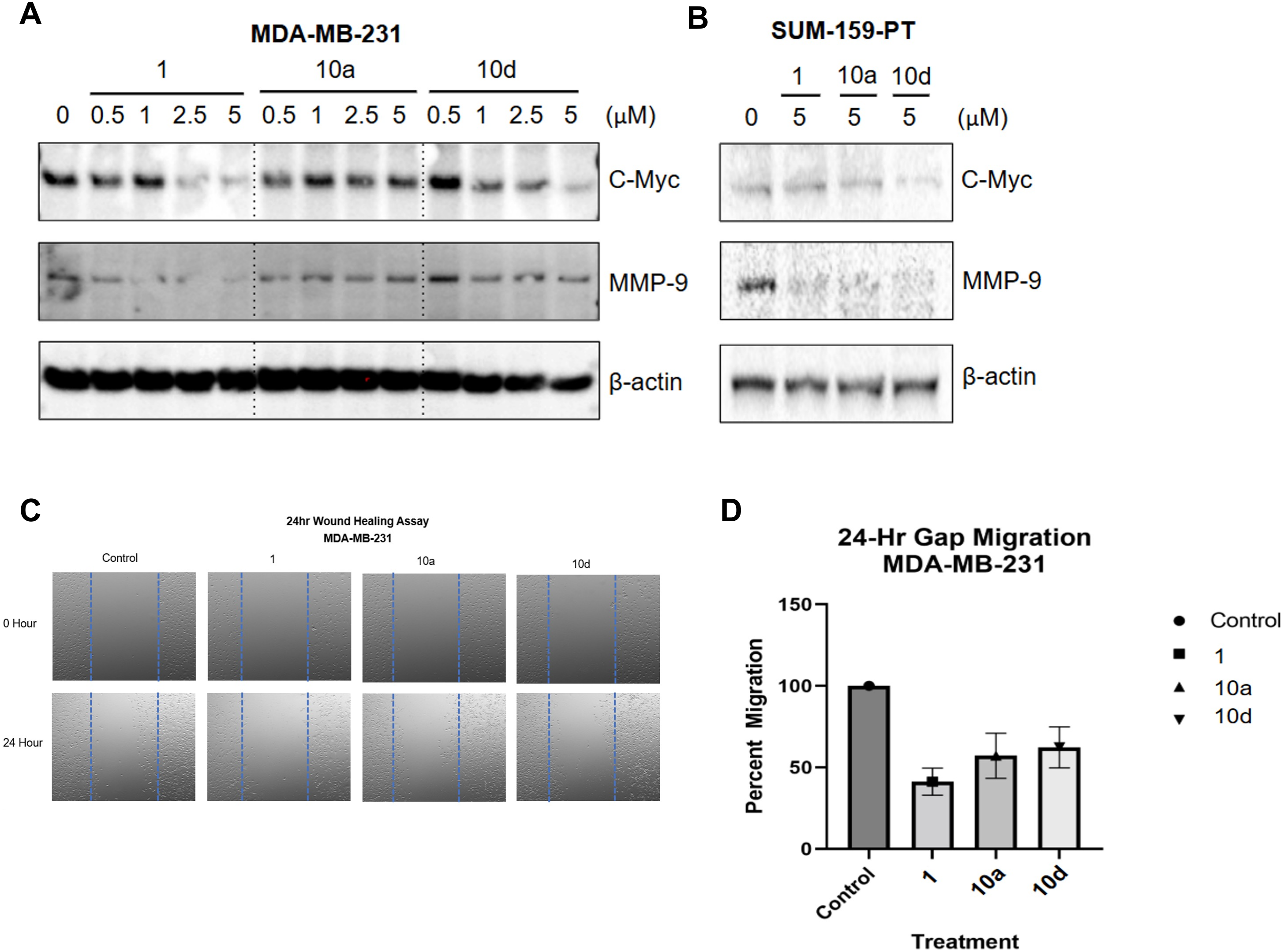
Salinomycin derivatives modulate c-Myc and MMP-9 expression and suppress wound closure in TNBC cells. **(A)** MDA-MB-231 cells were treated with salinomycin (**1**), **10a**, or **10d** at concentrations of 0.5, 1, 2.5, and 5 µM. Whole-cell lysates were analyzed by Western blotting for c-Myc and MMP-9 expression. **(B)** SUM-159-PT cells were treated with the indicated compounds (5 µM), and c-Myc and MMP-9 expression was assessed by Western blotting. β-Actin served as the loading control. **(C)** Representative images of the wound-healing assay performed in MDA-MB-231 cells treated with salinomycin (1), 10a, or 10d (5 µM). Images were acquired immediately after scratching (0h) and following 24 h of treatment. **(D)** Quantification of wound closure relative to untreated control cells using ImageJ software. Results are expressed as percentage migration relative to the control group.

To determine whether these molecular alterations were accompanied by changes in cancer cell migration, we performed a wound-healing assay in MDA-MB-231 cells. Treatment with salinomycin (**1**), **10a**, or **10d** at 5 µM reduced wound closure over 24h compared with untreated control cells (**Fig. 3C**). Quantitative analysis demonstrated that parental salinomycin reduced relative gap migration to approximately 40% of control, whereas **10a** and **10d** reduced migration to approximately 56% and 62%, respectively (**Fig. 3D**). Although parental salinomycin exhibited the greatest inhibitory effect, both derivatives retained substantial activity in reducing wound closure. Collectively, these findings demonstrate that salinomycin derivatives **10a** and **10d** modulate proteins associated with tumor progression and reduce wound closure in TNBC cells. These observations support further investigation of their potential to interfere with migration-associated malignant phenotypes.

### Salinomycin derivatives modulate VEGF-A expression and inhibit endothelial tube formation

Angiogenesis is a critical process in tumor growth and metastatic progression, providing the vascular network necessary for nutrient delivery, oxygen supply, and tumor dissemination. Vascular endothelial growth factor A (VEGF-A) is a key regulator of angiogenesis that promotes endothelial cell proliferation, migration, and vascular network formation [30]. Elevated VEGF-A expression has been associated with aggressive tumor behavior and poor clinical outcomes in TNBC. Given the importance of angiogenesis in TNBC progression, we investigated whether salinomycin (**1**) and its derivatives **10a** and **10d** could modulate VEGF-A expression and interfere with angiogenesis-associated cellular functions.

We first examined VEGF-A protein expression in MDA-MB-231 cells following treatment with increasing concentrations (0.5-5 µM) of salinomycin and its derivatives. Western blot analysis revealed differential effects on VEGF-A expression among the compounds (**Fig. 4A**). Parental salinomycin reduced VEGF-A expression across the tested concentrations, whereas derivative **10a** increased VEGF-A expression, particularly at higher concentrations. Treatment with **10d** also resulted in detectable VEGF-A expression across the concentration range, indicating that the derivatives exert distinct effects on this angiogenesis-associated protein. In contrast, treatment of SUM-159-PT cells with 5 µM salinomycin, **10a**, or **10d** reduced VEGF-A expression compared with untreated controls (**Fig. 4B**). These findings suggest that the effects of salinomycin derivatives on VEGF-A expression are dependent on the compound and cellular context.

**Figure 4.**
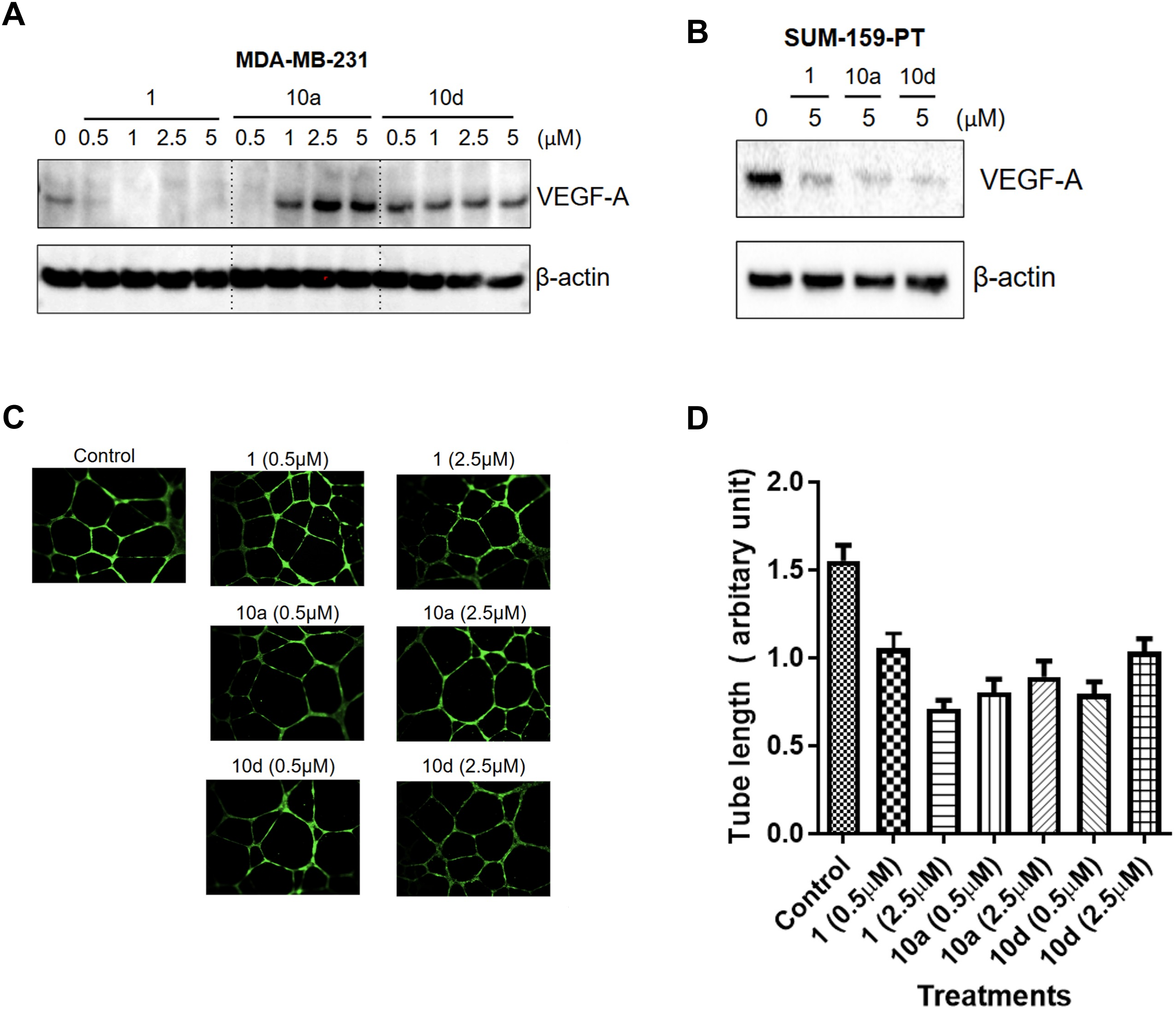
Salinomycin derivatives differentially regulate VEGF-A expression and inhibit endothelial tube formation. **(A)** MDA-MB-231 cells were treated with increasing concentrations (0.5, 1, 2.5, and 5 µM) of salinomycin (**1**), **10a**, or **10d**, followed by Western blot analysis of VEGF-A expression. **(B)** SUM-159-PT cells were treated with salinomycin (**1**), **10a,** or **10d** (5 µM each), and VEGF-A expression was examined by Western blotting. β-Actin served as the loading control. **(C)** Representative fluorescence images of capillary-like network formation by human umbilical vein endothelial cells (HUVECs) following treatment with salinomycin (**1**), **10a**, or **10d** at concentrations of 0.5 and 2.5 µM. **(D)** Quantification of total tube length using image analysis software. Results are expressed in arbitrary units relative to untreated control.

To determine whether these compounds could directly affect endothelial network formation, we performed an *in vitro* tube formation assay using human umbilical vein endothelial cells (HUVECs). Treatment with salinomycin (**1**), **10a**, or **10d** at 0.5 and 2.5 µM disrupted endothelial network formation compared with untreated controls (**Fig. 4C**). Quantitative analysis demonstrated that parental salinomycin reduced total tube length from approximately 1.55 arbitrary units in control cells to 1.05 and 0.70 at 0.5 and 2.5 µM, respectively (**Fig. 4D**). Similarly, **10a** reduced tube length to approximately 0.80 and 0.89, whereas **10d** reduced tube length to approximately 0.79 and 1.03 at the corresponding concentrations. Although parental salinomycin exhibited a greater reduction in tube length at 2.5 µM, both derivatives impaired endothelial network formation at the concentrations tested. Collectively, these findings demonstrate that salinomycin and its derivatives alter VEGF-A expression in TNBC cells and reduce endothelial tube formation *in vitro*. Despite their differential effects on VEGF-A expression, both **10a** and **10d** retained the ability to interfere with endothelial network formation, suggesting that their effects on angiogenesis-associated cellular functions may involve mechanisms beyond changes in tumor-cell VEGF-A expression alone.

### Salinomycin Derivatives promote apoptosis and impair clonogenic survival in TNBC cells

Having established the cytotoxic activity of salinomycin and its derivatives, we next investigated whether their growth-inhibitory effects were associated with apoptosis and impaired long-term clonogenic survival. Apoptosis is a critical mechanism through which anticancer agents eliminate malignant cells, whereas clonogenic survival reflects the ability of residual cancer cells to retain their reproductive capacity and establish new colonies following drug exposure. Because resistance to apoptosis and sustained clonogenic potential contribute to tumor persistence and therapeutic relapse, we evaluated the effects of salinomycin (**1**) and its derivatives **10a** and **10d** on these cellular processes in TNBC cells. To determine whether the compounds induced apoptosis, MDA-MB-231 cells were treated with 5 µM salinomycin (**1**), **10a**, or **10d** for 24h, followed by Annexin V/7-AAD staining. Flow cytometric analysis revealed an increase in apoptotic cell populations following treatment with all three compounds compared with untreated controls (**Fig. 5A**). Parental salinomycin increased the early apoptotic population from 5.0% in control cells to 9.97%, while the late apoptotic/dead population increased from 16.35% to 26.89%. Similarly, treatment with **10a** increased early apoptosis to 11.62% and late apoptosis/death to 25.18%, whereas **10d** increased these populations to 10.56% and 24.46%, respectively. Quantitative analysis further demonstrated that all three compounds increased early apoptotic and late apoptotic/dead populations relative to controls, with **10a** producing the greatest relative increase in early apoptosis (**Fig. 5B**). These findings indicate that both derivatives retain the ability to induce apoptotic cell death in TNBC cells.

**Figure 5.**
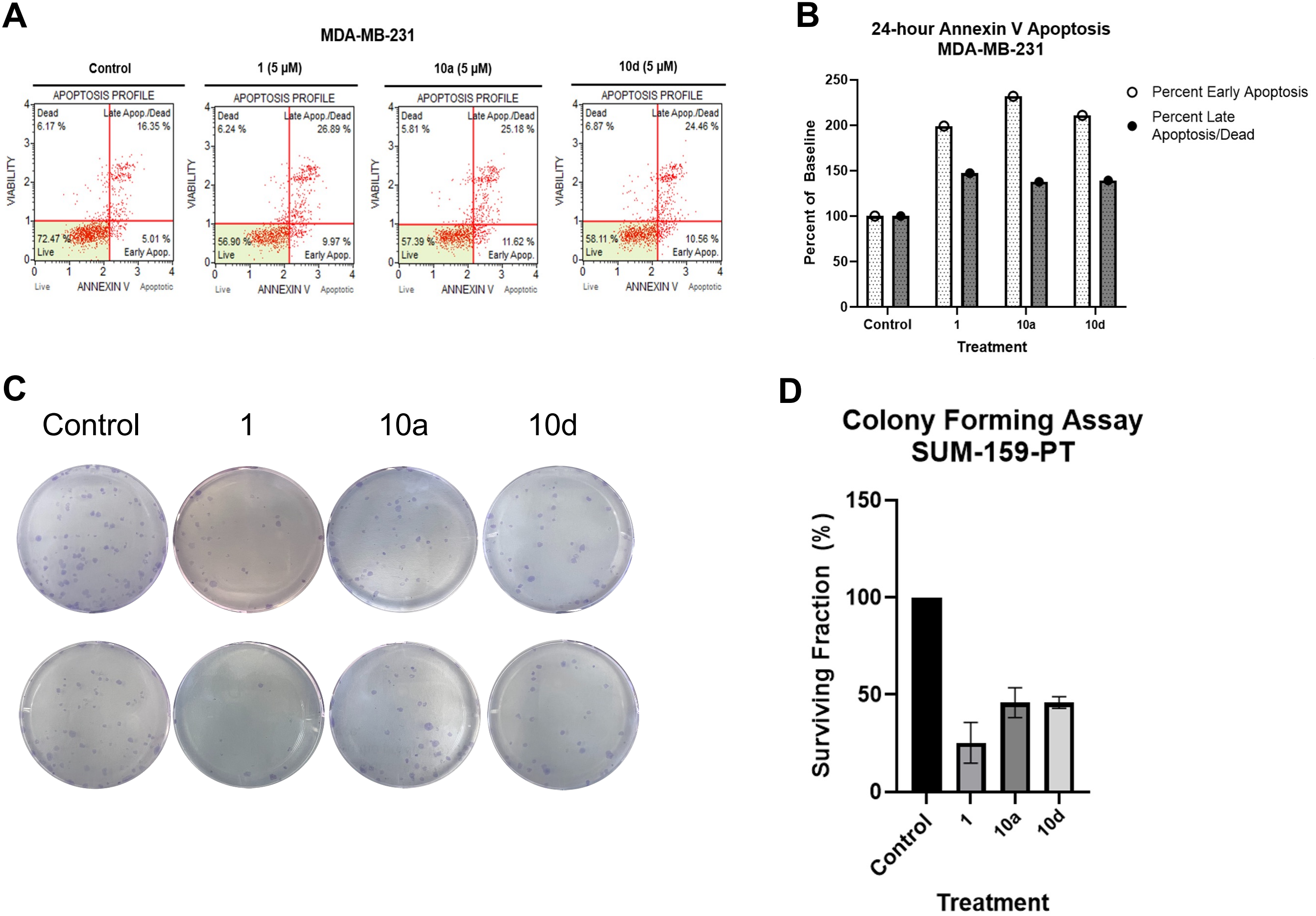
Salinomycin derivatives promote apoptosis and suppress clonogenic survival in TNBC cells. **(A)** MDA-MB-231 cells were treated with salinomycin (**1**), **10a**, or **10d** at 5 µM for 24h. Apoptosis was evaluated by Annexin V/7-AAD staining using the Muse® Cell Analyzer. Representative dot plots illustrate viable (Annexin V−/7-AAD−), early apoptotic (Annexin V+/7-AAD−), late apoptotic/dead (Annexin V+/7-AAD+), and dead (Annexin V−/7-AAD+) cell populations. **(B)** Quantification of early apoptotic and late apoptotic/dead cell populations following treatment. **(C)** Representative images of colony formation in SUM-159-PT cells following treatment with salinomycin (**1**), **10a**, or **10d** (5 µM) for 24h. Treated cells were subsequently replated at low density and cultured for 14 days to assess clonogenic survival. Colonies were fixed with methanol and stained with crystal violet. (**D**) Quantification of surviving fraction relative to untreated control cells.

We next examined whether the compounds could impair the long-term clonogenic survival of SUM-159-PT cells. Following treatment with 5 µM salinomycin (**1**), **10a**, or **10d** for 24h, cells were reseeded at low density and allowed to form colonies over 14 days. All three compounds markedly reduced colony formation compared with untreated controls (**Fig. 5C**). Quantitative analysis demonstrated that parental salinomycin reduced the surviving fraction to approximately 25% of control, whereas **10a** and **10d** reduced clonogenic survival to approximately 45% and 44%, respectively (**Fig. 5D**). Although parental salinomycin exhibited greater suppression of colony formation, both derivatives substantially impaired the ability of surviving TNBC cells to establish colonies following treatment. Collectively, these findings demonstrate that salinomycin derivatives **10a** and **10d** promote apoptotic cell death and reduce long-term clonogenic survival in TNBC cells.

### Salinomycin derivatives enhance olaparib- and gemcitabine-associated cytotoxicity in TNBC Cells

Despite advances in targeted therapies, treatment resistance remains a major challenge in TNBC, highlighting the need for combination strategies that improve therapeutic responses. Olaparib, a poly(ADP-ribose) polymerase (PARP) inhibitor, is particularly effective in tumors harboring defects in homologous recombination DNA repair, including BRCA1/2 mutations, whereas gemcitabine, a nucleoside analog, inhibits DNA synthesis and promotes cancer cell death [31]. However, intrinsic or acquired resistance can limit the effectiveness of both agents [32]. Given the cytotoxic and apoptosis-associated effects of salinomycin and its derivatives observed in our preceding experiments, we investigated whether these compounds could enhance the activity of olaparib and gemcitabine in TNBC cells.

We first compared the individual cytotoxic activities of salinomycin (**1**), **10a**, and **10d** with those of olaparib and gemcitabine in MDA-MB-231 and SUM-159-PT cells using the MTT assay. In MDA-MB-231 cells, salinomycin exhibited an IC₅₀ of 0.63 µM, whereas **10a** and **10d** demonstrated IC₅₀ values of 1.6 and 3.9 µM, respectively (**Fig. 6A-B**). Similarly, in SUM-159-PT cells, the IC₅₀ values were 1.75 µM for salinomycin, 1.0 µM for **10a**, and 6.25 µM for **10d**. In comparison, gemcitabine exhibited IC₅₀ values of 17.5 and 9.5 µM in MDA-MB-231 and SUM-159-PT cells, respectively, whereas olaparib showed limited cytotoxic activity in both cell lines (IC₅₀ >25 µM). These findings indicate that salinomycin and its derivatives exhibit substantial cytotoxic activity in TNBC cells, with **10a** demonstrating particularly promising potency in SUM-159-PT cells.

**Figure 6.**
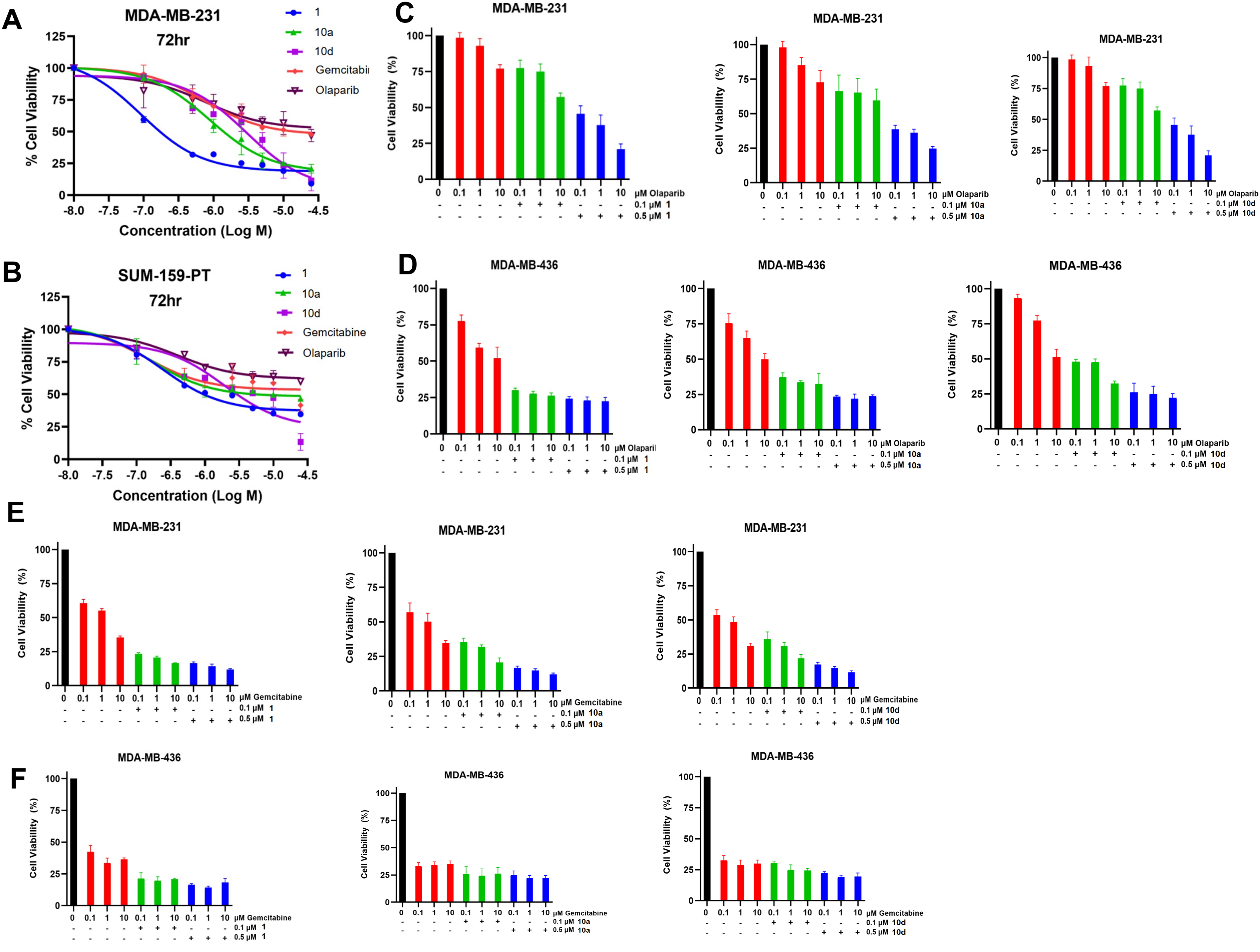
Salinomycin derivatives enhance the cytotoxic effects of olaparib and gemcitabine in TNBC cells. (**A, B**) Concentration-dependent effects of salinomycin (**1**), **10a**, **10d**, gemcitabine, and olaparib on the viability of MDA-MB-231 (**A**) and SUM-159-PT (**B**) cells following 72 h of treatment, as determined by MTT assay. (**C, D**) Effects of salinomycin and its derivatives in combination with olaparib on cell viability in BRCA1/2-wild-type MDA-MB-231 (**C**) and BRCA1-mutant MDA-MB-436 (**D**) cells. Cells were treated with the indicated concentrations of olaparib alone or in combination with salinomycin, **10a**, or **10d** with indicated amounts. (**E, F**) Comparative evaluation of cell viability following treatment with gemcitabine-based combinations in MDA-MB-231 and MDA-MB-436 cells. Cell viability was determined using the MTT assay and expressed as a percentage of untreated control cells.

We next investigated whether combining salinomycin or its derivatives with olaparib could improve cytotoxic responses in TNBC cells with different BRCA1 backgrounds. For this purpose, we evaluated MDA-MB-231 (BRCA1/2 wild-type) and MDA-MB-436 (BRCA1-mutant) cells. Treatment with olaparib in combination with low concentrations of salinomycin, **10a,** or **10d** (0.1, and 0.5µM) produced greater reductions in cell viability than olaparib alone (**Fig. 6C-D**). These effects were observed in both BRCA1/2 wild-type and BRCA1-mutant TNBC models, indicating that the enhanced cytotoxic response was not restricted to BRCA1-mutant cells. We further compared the effects of these combinations with gemcitabine-based treatments. Although gemcitabine alone generally exhibited greater cytotoxic activity than olaparib alone, combining gemcitabine with salinomycin or its derivatives produced cytotoxic responses that exceeded those observed with gemcitabine monotherapy under the tested conditions (**Fig. 6E-F**). Collectively, these findings demonstrate that salinomycin derivatives **10a** and **10d** retain potent cytotoxic activity and enhance the effects of olaparib in TNBC cells with distinct BRCA1 backgrounds. These observations support further investigation of salinomycin-derived compounds as potential components of combination treatment strategies for TNBC, particularly in tumors exhibiting limited sensitivity to PARP inhibition alone.

### Salinomycin Derivatives Modulate the LRP6/GSK3β/β-Catenin Signaling Axis in TNBC Cells

Given the observed effects of salinomycin and its derivatives on cell viability, apoptosis, clonogenic survival, migration-associated proteins, and endothelial tube formation, we next investigated whether these biological responses were accompanied by alterations in Wnt/β-catenin signaling. To address this, we examined key regulatory components of the pathway, including phosphorylated LRP6, GSK3β, and β-catenin, in MDA-MB-231 and SUM-159-PT cells. Importantly, phosphorylation of β-catenin at Ser675 is generally associated with enhanced protein stability and transcriptional activity, whereas phosphorylation at Ser45 and Thr41 contributes to its recognition by the degradation machinery [33]. Thus, changes at these phosphorylation sites provide insight into distinct mechanisms regulating β-catenin signaling.

In MDA-MB-231 cells, treatment with 5 µM salinomycin (**1**), **10a**, or **10d** altered the phosphorylation profiles of multiple Wnt/β-catenin pathway components (**Fig. 7A**). All three compounds reduced phospho-LRP6 abundance relative to untreated controls, suggesting attenuation of receptor-associated signaling. Changes were also observed in GSK3β expression and phosphorylation, although the responses varied among the compounds. Furthermore, treatment altered β-catenin phosphorylation at Ser675 and Thr41/Ser45, indicating that salinomycin and its derivatives influence regulatory processes associated with β-catenin stability and activity. We next examined these signaling proteins in SUM-159-PT cells to determine whether similar responses occurred in another TNBC model. Consistent with the observations in MDA-MB-231 cells, treatment with salinomycin and its derivatives reduced phospho-LRP6 abundance (**Fig. 7B**). Alterations in GSK3β phosphorylation and β-catenin phosphorylation at Ser675 and Thr41/Ser45 were also observed, although the magnitude and direction of these changes differed among treatments. These findings indicate that salinomycin derivatives modulate multiple components of the Wnt/β-catenin signaling axis, with downstream responses varying according to the cellular context. Collectively, these findings suggest that modulation of Wnt/β-catenin-associated signaling may contribute to the anticancer activity of salinomycin derivatives in TNBC cells.

**Figure 7.**
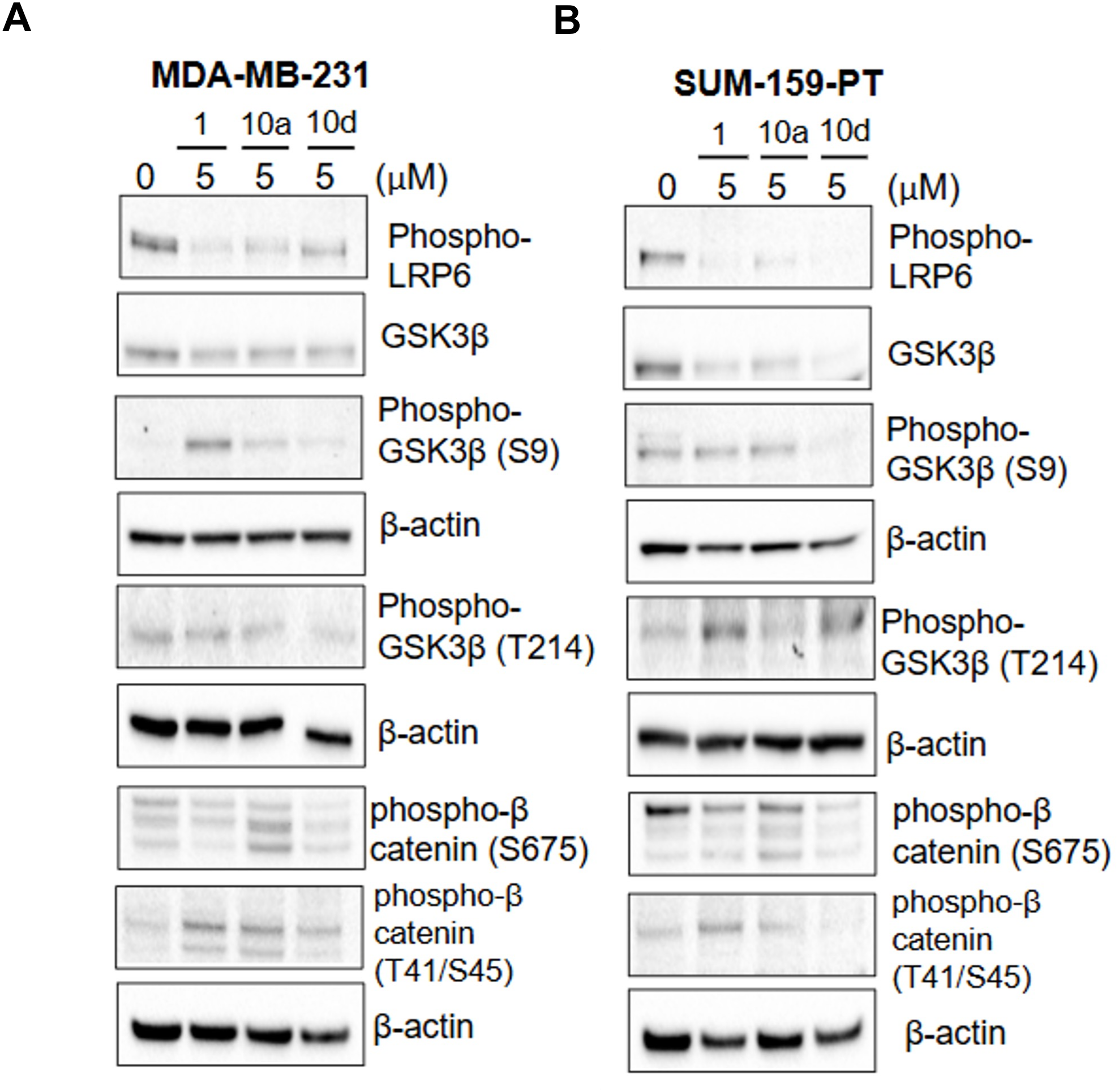
Salinomycin derivatives modulate the LRP6/GSK3β/β-catenin signaling axis in TNBC cells. (**A, B**) MDA-MB-231 (**A**) and SUM-159-PT (**B**) cells were treated with salinomycin (**1**), **10a**, or **10d** at 5 µM. Whole-cell lysates were subjected to Western blot analysis to examine the expression of phosphorylated LRP6 (phospho-LRP6), total GSK3β, phosphorylated GSK3β at Ser9 and Thr214, and phosphorylated β-catenin at Ser675 and Thr41/Ser45. β-Actin served as the loading control. Representative immunoblots are shown.

### Salinomycin derivatives exhibit improved *in vivo* tolerability

Despite its potent anticancer activity, the systemic toxicity of salinomycin remains a major obstacle to its therapeutic development. To determine whether structural modification could improve its tolerability, we conducted a preliminary *in vivo* dose-tolerability study comparing parental salinomycin (**1**) with its derivatives **10a** and **10d**. Athymic BALB/c mice received intraperitoneal injections of the compounds twice weekly, and tolerability was assessed based on mortality and body-weight changes.

Parental salinomycin was tolerated at a dose of 5 mg/kg, whereas both derivatives were tolerated at doses up to 20 mg/kg under the same experimental conditions (**Supplementary Fig. S1**). Thus, structural modification of salinomycin resulted in a fourfold increase in the highest tolerated dose, suggesting a substantial improvement in its preliminary in vivo tolerability profile. These findings demonstrate that the structural modifications introduced into **10a** and **10d** preserve anticancer activity while improving tolerability relative to parental salinomycin. This improvement provides a promising foundation for further preclinical development and evaluation of their therapeutic potential in TNBC.

## Discussion

TNBC remains a significant therapeutic challenge because of its aggressive clinical behavior, molecular heterogeneity, and propensity for recurrence and metastasis [34]. Although chemotherapy, immunotherapy, and targeted agents have improved treatment outcomes in selected patient populations, resistance and treatment-related toxicity continue to limit durable responses. Salinomycin, a polyether ionophore with reported activity against cancer cells and cancer stem-like populations, has attracted considerable interest as a potential anticancer agent [5]. However, its systemic toxicity has hindered therapeutic development. In the present study, we synthesized and evaluated novel salinomycin derivatives, focusing on **10a** and **10d**, to determine whether structural modification could preserve anticancer activity while improving tolerability. Our findings demonstrate that both derivatives retain cytotoxic and pro-apoptotic activity, impair clonogenic survival and migration- and angiogenesis-associated cellular functions, enhance the cytotoxic effects of established anticancer agents, and modulate components of the Wnt/β-catenin signaling pathway. Importantly, these activities were accompanied by a fourfold increase in the highest tolerated dose in a preliminary animal study, highlighting the potential value of this medicinal chemistry approach.

The cytotoxicity studies demonstrated that the biological consequences of salinomycin modification depend on both compound structure and cellular context. Although parental salinomycin exhibited greater potency than the derivatives in several TNBC models, **10a** retained substantial activity and showed enhanced potency in selected cell lines. This variation is particularly relevant because TNBC comprises molecular heterogeneous tumors with distinct signaling dependencies and treatment responses. Importantly, reduced cytotoxic potency relative to a parent compound does not necessarily indicate inferior therapeutic potential, particularly when structural modifications improve tolerability. The principal objective of developing salinomycin derivatives is therefore not simply to maximize cytotoxicity, but to identify compounds that maintain meaningful anticancer activity at better-tolerated doses. Our findings support this approach and suggest that **10a** and **10d** warrant further investigation as candidates for optimizing the balance between anticancer potency and systemic tolerability.

Beyond short-term cytotoxicity, the derivatives influenced two important determinants of tumor cell survival: apoptosis and clonogenic capacity. Annexin V/7-AAD analysis demonstrated increased apoptotic cell populations following treatment with salinomycin and both derivatives, indicating that apoptosis contributes to their cytotoxic effects. Changes in apoptosis-associated proteins, including Mcl-1, Bcl-2, Bcl-xL, caspase-3, and PARP, were also observed, although these responses were not uniformly concentration-dependent. These findings suggest that the compounds influence cellular survival pathways, but do not establish a single dominant apoptotic mechanism. In particular, alterations in full-length caspase-3 or PARP abundance should not be interpreted as definitive evidence of caspase activation without demonstrating the corresponding cleavage products. Notably, the derivatives also substantially reduced colony formation following transient treatment, indicating that their biological effects extend beyond immediate loss of metabolic activity. Because clonogenic survival reflects the capacity of residual cancer cells to undergo sustained proliferation, suppression of colony formation is particularly relevant to therapeutic resistance and tumor regrowth. Together, these findings indicate that the derivatives affect both short-term cell survival and longer-term proliferative potential.

An additional important finding was the ability of salinomycin derivatives to interfere with cellular processes associated with tumor progression. TNBC is characterized by aggressive invasive behavior, and the acquisition of migratory and extracellular matrix-remodeling capabilities contributes to metastatic dissemination. We therefore examined c-Myc and MMP-9, which participate in tumor cell proliferation and invasion-associated processes, respectively. Treatment with salinomycin and its derivatives altered the expression of these proteins, with differences in response among compounds and cell lines. These molecular changes were accompanied by reduced wound closure in MDA-MB-231 cells, suggesting that the derivatives impair cellular functions associated with migration. Although parental salinomycin produced the greatest reduction in wound closure, both **10a** and **10d** retained substantial activity. These observations are consistent with reports implicating Wnt/β-catenin signaling in TNBC migration and invasion. Nevertheless, because wound closure is influenced by both migration and cell proliferation, additional experiments that control treatment-associated cytotoxicity will be necessary to determine whether the derivatives directly inhibit migratory behavior.

Angiogenesis represents another critical component of tumor progression, and interference with endothelial network formation may complement the direct cytotoxic effects of anticancer agents. We observed that salinomycin and its derivatives reduced endothelial tube formation at relatively low concentrations, indicating that these compounds affect angiogenesis-associated endothelial functions. Interestingly, their effects on VEGF-A expression differed between TNBC cell lines. Whereas parental salinomycin reduced VEGF-A expression in MDA-MB-231 cells, the derivatives produced distinct responses, including increased VEGF-A expression following **10a** treatment. In contrast, VEGF-A expression was reduced by all three compounds in SUM-159-PT cells. These findings suggest that modulation of VEGF-A alone cannot fully explain the observed impairment of endothelial tube formation. Because salinomycin is an ionophore capable of affecting multiple cellular processes, the derivatives may influence endothelial network formation through additional mechanisms involving cell viability, cytoskeletal organization, or other angiogenic signaling pathways. Furthermore, VEGF-A expression was examined in tumor cells, whereas tube formation was evaluated directly in endothelial cells, precluding a definitive causal connection between these observations. Nevertheless, the combined findings identify angiogenesis-associated cellular functions as another potentially relevant component of the biological activity of these derivatives.

The combination studies further highlight the potential utility of salinomycin derivatives in TNBC treatment strategies. PARP inhibitors such as olaparib exploit deficiencies in homologous recombination DNA repair and have demonstrated clinical benefit in selected patients with BRCA1/2-mutated breast cancer [35]. However, intrinsic and acquired resistance limit their broader effectiveness, particularly in tumors retaining functional homologous recombination repair. In our study, olaparib exhibited limited single-agent cytotoxicity in BRCA1/2-wild-type MDA-MB-231 cells, whereas its combination with salinomycin or either derivative produced greater reductions in cell viability. Enhanced cytotoxic responses were also observed in BRCA1-mutant MDA-MB-436 cells. These findings suggest that salinomycin derivatives may enhance the activity of PARP inhibition across different BRCA1 backgrounds. However, the present data does not establish pharmacological synergy or demonstrate that the combinations impair homologous recombination repair. Further studies examining DNA damage accumulation, RAD51 recruitment, and formal drug-interaction models will be required to determine whether these compounds directly influence DNA repair capacity or produce complementary cytotoxic effects through independent mechanisms.

A particularly important aspect of the present study is the identification of Wnt/β-catenin-associated signaling as a potential molecular connection between the diverse biological effects of salinomycin derivatives. Aberrant Wnt/β-catenin activation has been implicated in TNBC progression, cancer stem cell maintenance, migration, invasion, and therapeutic resistance [36]. Previous studies have demonstrated that salinomycin suppresses Wnt signaling through effects on LRP6, an essential co-receptor required for canonical Wnt pathway activation [37]. Consistent with these observations, we found that parental salinomycin and both derivatives reduced phospho-LRP6 abundance in MDA-MB-231 and SUM-159-PT cells. This finding is particularly relevant because LRP6 phosphorylation is an early regulatory event in canonical Wnt signaling, and its attenuation may influence downstream β-catenin-dependent transcriptional responses. To further explore this possibility, we examined GSK3β and site-specific β-catenin phosphorylation. GSK3β is a central component of the β-catenin destruction complex, although its activity is regulated by multiple signaling mechanisms. Phosphorylation of GSK3β at Ser9 is generally associated with inhibition of kinase activity, whereas phosphorylation of β-catenin at Ser45, followed by phosphorylation at Thr41, Ser37, and Ser33, contributes to its recognition by the ubiquitin-proteasome degradation machinery. In contrast, β-catenin phosphorylation at Ser675 has been associated with enhanced transcriptional activity. Treatment with salinomycin and its derivatives altered these phosphorylation events, including changes consistent with reduced β-catenin-associated signaling under selected experimental conditions. However, the responses were not uniform across compounds and cell lines, indicating that the derivatives may influence multiple regulatory processes rather than producing an identical signaling response in every TNBC model. Importantly, changes in phosphorylation alone do not establish β-catenin degradation or suppression of its transcriptional activity. Nevertheless, the combined alterations in phospho-LRP6, GSK3β, and β-catenin support the hypothesis that the derivatives modulate the Wnt/β-catenin signaling network.

The potential significance of these findings extends beyond the signaling measurements themselves. Wnt/β-catenin signaling regulates transcriptional programs associated with proliferation, stemness, epithelial–mesenchymal transition, and invasive behavior [38]. Previous experimental studies have demonstrated that suppression of this pathway can reduce migration and invasion in TNBC models. Thus, the changes in Wnt/β-catenin-associated proteins observed in our study provide a plausible molecular framework for interpreting the reductions in c-Myc and MMP-9 expression, clonogenic survival, and wound closure. The effects on VEGF-A expression and endothelial tube formation may also involve interactions between Wnt signaling and angiogenesis-associated pathways. However, these relationships should be regarded as mechanistic hypotheses rather than established causal connections. Functional studies assessing β-catenin-dependent transcription, nuclear localization, and pathway rescue will be necessary to determine the extent to which Wnt/β-catenin modulation mediates the anticancer effects of **10a** and **10d**.

Importantly, the potential translational advantage of these derivatives was supported by preliminary *in vivo* tolerability findings. Although parental salinomycin exhibited substantial toxicity, both **10a** and **10d** were tolerated at doses up to 20 mg/kg, compared with 5 mg/kg for the parent compound, representing a fourfold increase in the highest tolerated dose under the experimental conditions. This observation is particularly meaningful because the derivatives retained substantial anticancer activity despite showing somewhat reduced potency in certain *in vitro* assays. The findings suggest that structural modification may improve the balance between anticancer activity and systemic tolerability, a central objective in the development of salinomycin-based therapeutics. Nevertheless, the dose-finding study involved small animal cohorts and was not designed to establish comprehensive toxicological safety or an efficacy-based therapeutic index. Future studies incorporating pharmacokinetic characterization, organ-specific toxicity assessment, and antitumor efficacy in xenograft models will be essential to determine whether the improved tolerability translates into a meaningful therapeutic advantage.

In conclusion, the present study demonstrates that structural modification of salinomycin can preserve substantial anticancer activity while improving preliminary *in vivo* tolerability and establish a foundation for further mechanistic and preclinical evaluation of salinomycin derivatives as potential therapeutic candidates for TNBC.

## Acknowledgments

This work was supported by Rowan University and research grants from the New Jersey Health Foundation (SCJ) and Camden Cancer Research Center (MKP). This research was also supported, in part, by the National Institutes of Health (NIH) through grants R15CA290481 (MKP, SCJ) and R16GM153547 (MKP, SCJ).

## Figure Legends

**Supplementary Figure S1.**
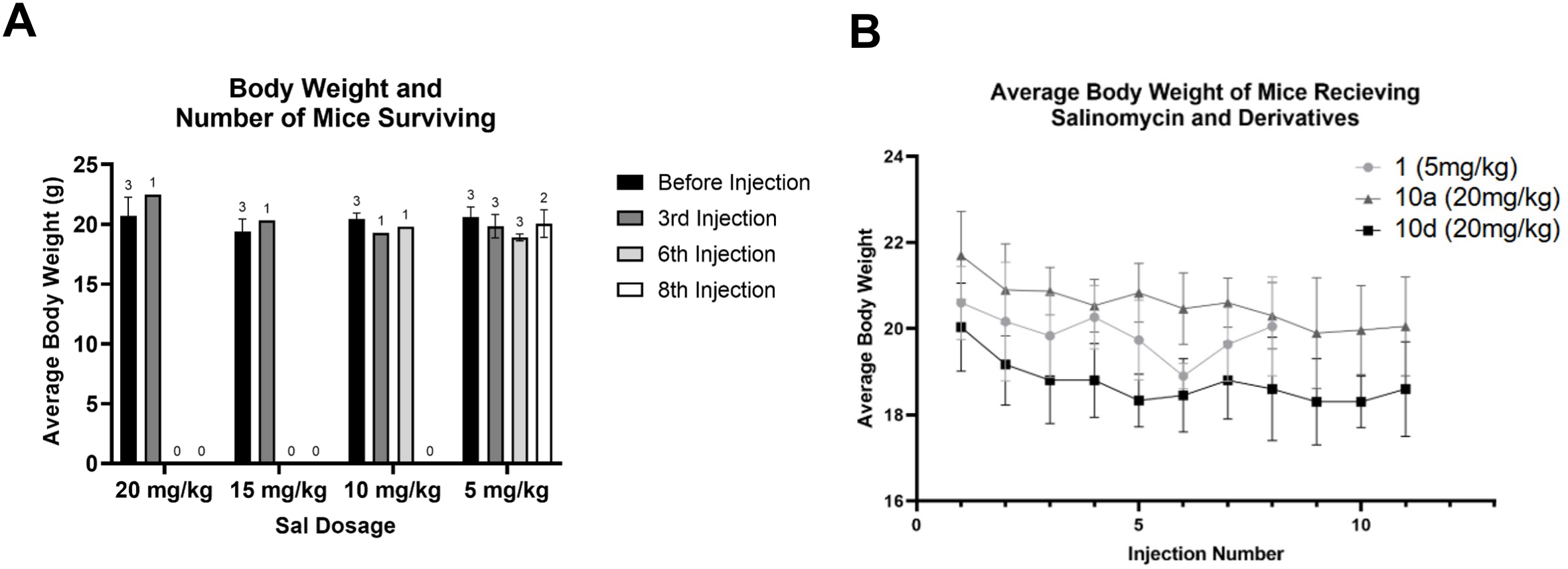
Structural modification of salinomycin improves preliminary in vivo tolerability. Athymic BALB/c mice (n = 3 per dose group) received intraperitoneal injections of parental salinomycin (**1**) or its derivatives **10a** and **10d** twice weekly for up to four weeks. Tolerability was evaluated based on mortality and changes in body weight, with toxicity defined as mortality or body-weight loss exceeding 10% of the initial body weight. The highest tolerated dose was 5 mg/kg for parental salinomycin and 20 mg/kg for both derivatives, representing a fourfold increase in the highest tolerated dose under the experimental conditions.

